# SCOPE: A generative model for decoding cellular evolution from unpaired single-cell transcriptomic snapshots via Schrödinger Bridge

**DOI:** 10.64898/2026.12.21.775627

**Authors:** Yingduo Liu, Jiamin Zou, Yicheng Chen, Shuzhen Ding, Zhou Yu, Jingsi Ming

## Abstract

The dynamic evolution of cell fate is a fundamental scientific question in developmental biology, disease modeling, and regenerative medicine. While single-cell RNA-sequencing provides high-resolution snapshots of cellular states, the destructive nature of the technology means that longitudinal tracking of individual cells is often impossible, resulting in unpaired temporal data. This poses a significant hurdle for reconstructing developmental trajectories. Here, we introduce SCOPE, a novel generative model that learns evolutionary dynamics from unpaired snapshots. By formulating cellular differentiation as a generalized multi-stage Schrödinger Bridge problem, SCOPE is able to learn continuous, interpretable, and physically consistent evolutionary dynamics while establishing fine-grained correspondences between individual cellular states. We validate SCOPE on multiple datasets to show that it can generate complete and high-resolution trajectories, interpolate missing time points, predict shifts in cell fate through gene perturbation, and capture spatiotemporal structure, opening new avenues for dissecting the mechanisms of cell fate determination.

## Introduction

The dynamic evolution of cell state is a central question in understanding developmental biology, disease progression, and regenerative medicine. In processes such as embryonic development, tissue homeostasis, and tumor heterogeneity formation, cells continuously transition through transcriptional states, making decisions that determine their final fates. The rapid development of single-cell and spatial transcriptomics technologies has provided unprecedented resolution to characterize cellular heterogeneity and differentiation trajectories, laying the foundation for constructing high-resolution maps of cell fate dynamics^1–3^. However, a key limitation is that most time-course scRNA-seq studies are cross-sectional or “unpaired”, providing only snapshots of a cell population at discrete time points. This fundamental challenge has spurred the development of computational methods to infer cellular trajectories.

Trajectory inference in single-cell omics aims to reconstruct the latent paths through which cells evolve from progenitor to terminal states. Classical methods such as Monocle^4–6^, Slingshot^7^, and PAGA^8^ focus on pseudotime ordering, constructing tree- or graph-like structures in embedding space to model state transitions. These methods primarily infer a pseudotime ordering from static snapshots, thus struggling to capture the continuous differentiation process in real physical time. A subsequent line of work has leveraged optimal transport (OT) theory to capture dynamic transitions between cell populations across timepoints. Methods like Waddington-OT^9^ and TrajectoryNet^10^ model population-level dynamics by solving distribution-matching problems. However, these approaches typically focus on macroscopic population shifts and face limitations in reconstructing coherent individual trajectories and in generative capacity.

More recently, deep generative models have shown promise in learning the underlying manifold of cellular states, though they pursue this goal through distinct philosophies. On one hand, diffusion models^11–13^, which define a stochastic forward process that gradually adds noise and a learned reverse process that denoises to recover realistic samples, have been adapted to single-cell omics generation tasks successfully. Frameworks like scDiffusion^14^ excel at the conditional generation of high-quality data distributions. In such frameworks, evolutionary paths are typically inferred by guiding the generative process with an additional assistant model, usually a classifier for the time conditions, rather than being an intrinsic dynamic of the model itself. On the other hand, another flavor of work directly models the developmental process using neural stochastic differential equations (SDEs). Foundational methods in this area, such as PRESCIENT^15^, model cell differentiation by learning the deterministic dynamics, the drift term of the SDE, to capture governing forces of development. This approach was further generalized by scDiffEq^16^, which refines the framework by using a distinct neural network to approximate the stochastic dynamics, or the diffusion term, of the SDE. However, despite their increasing sophistication and differing generative strategies, ranging from conditional state generation to the explicit modeling of deterministic and stochastic dynamics, these state-of-the-art methods are not inherently designed to establish fine-grained correspondence between individual cellular states. This leaves a critical gap in precisely mapping how specific cells transition and relate to one another within the broader developmental landscape. Schrödinger Bridge^17^, which aims to identify the most probable stochastic evolution between two observed distributions, can also be adpoted for cellular dynamics modeling. However, directly solving the Schrödinger Bridge problem is computationally challenging. While some approaches reformulate it as an optimization problem, such as NLSB^18^, this often precludes the integration of prior knowledge, making the quality of the distributional matching entirely dependent on the optimization solver. This can lead to suboptimal pairings in complex cellular differentiation scenarios.

Here, we propose SCOPE (**SC**hrödinger traject**O**ry **P**r**E**diction), a generative model designed to learn the continuous mapping between unpaired temporal snapshots of scRNA-seq data under the Schrödinger Bridge framework. Based on the Schrödinger Bridge theory, SCOPE can absorb advantages of both generative model and optimal transported matching^19,20^, producing interpretable and physically consistent paths (Fig. 1a). Our approach follows a two-phase training strategy: the pre-training phase aims to establish a base bridge model; and the fine-tuning phase focuses on fine-grained correspondece learning. In order to handle the imbalance and fluctuation of cellular differenctiation, the evolutionary graph is incorporated as prior knowledge for pre-matching. Comprehensive analyses across multiple datasets demonstrate the superior performance of SCOPE in generating reliable and accurate trajectories, particularly for those with complex topologies. SCOPE further exhibits substantial potential in recovering lineage relationships, elucidating molecular dynamics under gene perturbations and revealing spatiotemporal evolutionary patterns.

**Figure 1:**
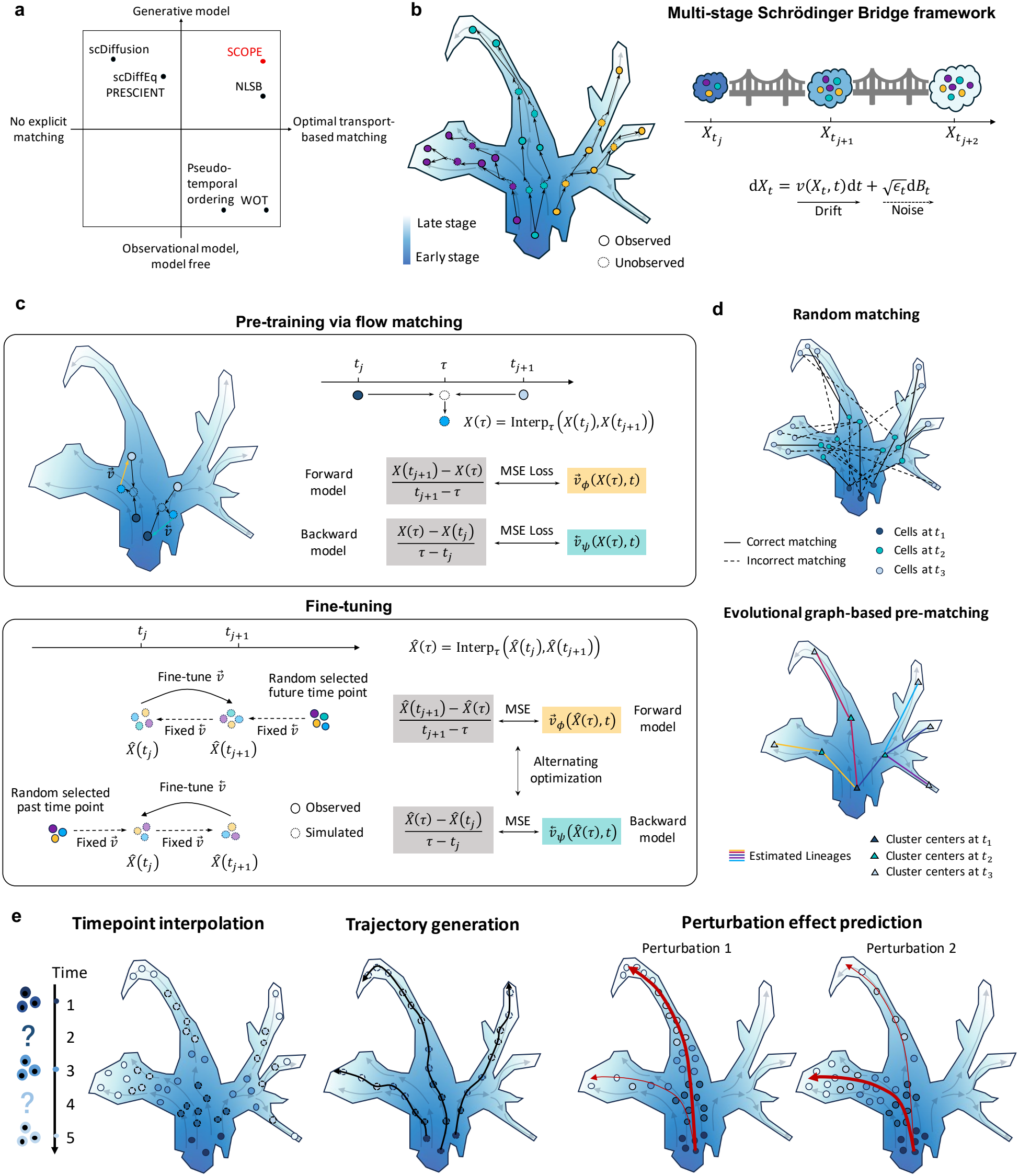
A Schrödinger Bridge based generative model of cellular differentiation. **a** Existing methods can be described by their modeling paradigm (y-axis) and their cell matching strategy (x-axis). **b**. SCOPE is a multi-stage Schrödinger Bridge framework that models the underlying dynamics process with cell observations at discrete time points. The cellular evolution is governed by a stochastic differential equation, which decomposes into a deterministic drift component and a stochastic noise component. **c**. SCOPE is trained via a two-phase framework consisting of pre-training and fine-tuning. The pre-training scheme involves training two neural networks to learn the velocity field in the forward and backward model between distributions at every two adjacent time points. In the fine-tuning phase, the forward model and the backward model is optimized alternatingly by performing flow matching on the samples from simulated SDEs using the stop-gradient version of model parameters. **d**. Instead of random matching, an evolutionary graph-based pre-matching strategy can be applied to generate biologically more meaningful pairs for training. **e**. SCOPE can be applied for timepoint interpolation, trajectory generation and perturbation effect predcition.

## Results

### Method overview

SCOPE models cellular differentiation based on gene expressions with a stochastic differential equation (Fig. 1b):

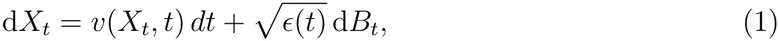

where *X*_*t*_ ∈ ℝ^*d*^ represents the latent state of a cell (e.g., in PCA space) at time *t, v*(*X*_*t*_, *t*) is a drift vector field that captures the instantaneous trend of the cellular differentiation process, *ϵ*(*t*) is a time-dependent diffusion coefficient, and *B*_*t*_ denotes a standard multidimensional Brownian motion.

Our goal is to estimate the drift term *v*(*X*_*t*_, *t*) in order to obtain a generative model capable of predicting the future fate of a cell given its initial state. However, this task is inherently ill-posed due to data limitations: the observations are unpaired and only available at a few discrete time points. Suppose there are *m* + 1 observed time points *t*_0_, *t*_1_, …, *t*_*m*_, with observed populations or distributions *π*_0_, *π*_1_, …, *π*_*m*_. The challenge can be precisely formulated as a multi-stage Schrödinger Bridge problem which aims to identify an optimal stochastic process that connect an entire time-indexed sequence of observed distributions while minimizing its deviation from a reference process:

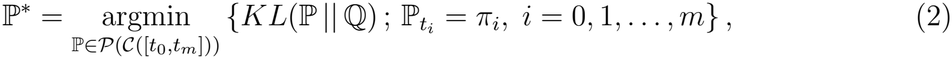

where ℙ is the distribution (path measure) of the stochastic process *X*_*t*_, ℙ_*t*_(*x*) = *P*(*X*_*t*_ = *x*) is its marginal distribution at time *t*, 𝒞([*t*_0_, *t*_*m*_]) = *C*([*t*_0_, *t*_*m*_], ℝ^*d*^) denotes the space of continuous trajectories over the full time interval, ℚ is the reference path measure induced by a scaled

Browian motion, i.e. a process driven by 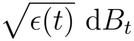, and *KL* is the Kullback-Leibler (KL) divergence. The marginal constraints 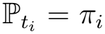 ensure that the learned dynamics align with the empirical distributions at all observed time points.

Directly solving the Schrödinger Bridge problem is computationally challenging. To enhance stability and scalability, we adopt a bidirectional *α*-DSBM procedure^19^, which concurrently learn the vector fields, *v*(*X*_*t*_, *t*), which are parameterized using deep neural networks for both the forward and backward processes. The model is trained by encouraging the learned SDE to match the properties of a reference Brownian bridge connecting sampled cell states among the time points. The *α*-DSBM is a parametric implementation of *α*-Iterative Markovian Fitting (*α*-IMF) and this family of algorithms converges to Schrödinger Bridge for *α* ∈ (0, 1]. Compared with previous DSBM methods^13,21^, the bidirectional *α*-DSBM avoids the need for full model retraining or extensive sample caching, making it particularly well-suited for large-scale scRNA-seq datasets.

The training procedure followed the two-stage pre-training and fine-tuning strategy (Fig. 1c, Methods). In the pre-training phase, the forward and backward models are trained via flow matching using selected samples from consecutive time point. Subsequently, in the fine-tuning phase, the forward and backward models are trained iteratively by using generated samples from simulated SDEs. The fine-tuning procedure enables the interaction between the forward and backward models and the mitigation of error accumulation, thus calibrating the pre-trained model to achieve a more refined and accurate matching. To guide the sampling procedure, we employ an evolutionary graph derived from clustering to provide prior knowledge for pre-matching instead of random sampling (Fig. 1d, Methods). This also allows us to assign weights to the evolutionary paths to handle the imbalance and fluctuation of cellular differentiation, enabling the model to generate more natural and precise trajectories.

Once trained, the model can simulate evolutionary trajectories, and the learned dynamics can be analyzed to infer gene expression changes and intermediate cellular states along the modeled evolutionary paths (Fig. 1e). Specifically, it enables a precise tracing of cell differentiation routes from given initial states to achieve high-fidelity prediction of their fates. Subsequently, it guarantees a robust interpolation of unobserved intermediate states, effectively predicting cell distributions at held-out time points. Crucially, SCOPE can execute in silico genetic perturbations, such as simulating specific gene overexpressions or knockdowns, to reliably estimate the impact of individual genes on cell developments.

### SCOPE excels at predicting cell fate and interrogating its drivers

To rigorously benchmark SCOPE’s generation performance and validate its biological utility, we used a well-characterized public dataset of mouse bone marrow hematopoietic stem cells, originally generated to investigate cell fate decisions during hematopoiesis^22^. The dataset was created by performing single-cell RNA sequencing on cells sampled at days 2, 4, and 6. To first evaluate SCOPE’s ability to learn a continuous representation of the differentiation process with a correct distribution, we conducted a comprehensive benchmarking study against state-of-the-art (SOTA) methods, PRESCIENT^15^ and scDiffEq^16^. The methods are trained using a complete dataset across three days, and then applied to forecast the cell state distributions at Day 4 and Day 6 using the Day 2 cell population as the initial condition. As visualized in Fig. 2a, SCOPE shows superior performance in generating smooth and continuous cellular evolutionary trajectories, faithfully representing a gradual differentiation process. However, the trajectories inferred by competing methods contain biologically implausible jumps and discontinuities, offering a clear qualitative advantage from the outset. To investigate the impact of the components in our framework, we considered three model variants, a backbone without the pre-matching strategy (SCOPE B), a fine-tuned version on the backbone (SCOPE F), and the backbone enhanced with a pre-matching strategy (SCOPE B-PM). Both strategies show strong effects for trajectory generation, as the fine tuning stage aims to forge calibrate the learned drifts into the dynamic solution of entropy-regularized optimal transport, while the pre-matching strategy aims to guide the backbone with a pre-defined evolutionary graph. To quantitatively assess the accuracy of the generated samples, we compared the generated cell populations at Day 4 and Day 6 with the real ones. All variants of our model decisively outperformed SOTA methods, and the full model SCOPE achieves the lowest Wasserstein distance (Fig. 2b) and the most accurate recapitulation of the topology and density on the ground-truth data (Fig. 2c and Supplementary Fig. S1), establishing it as the top-performing model. Collectively, these results demonstrate that our framework excels at capturing the complex dynamics of cell differentiation, enabling high-fidelity predictions of both continuous cellular journeys and future population landscapes.

**Figure 2:**
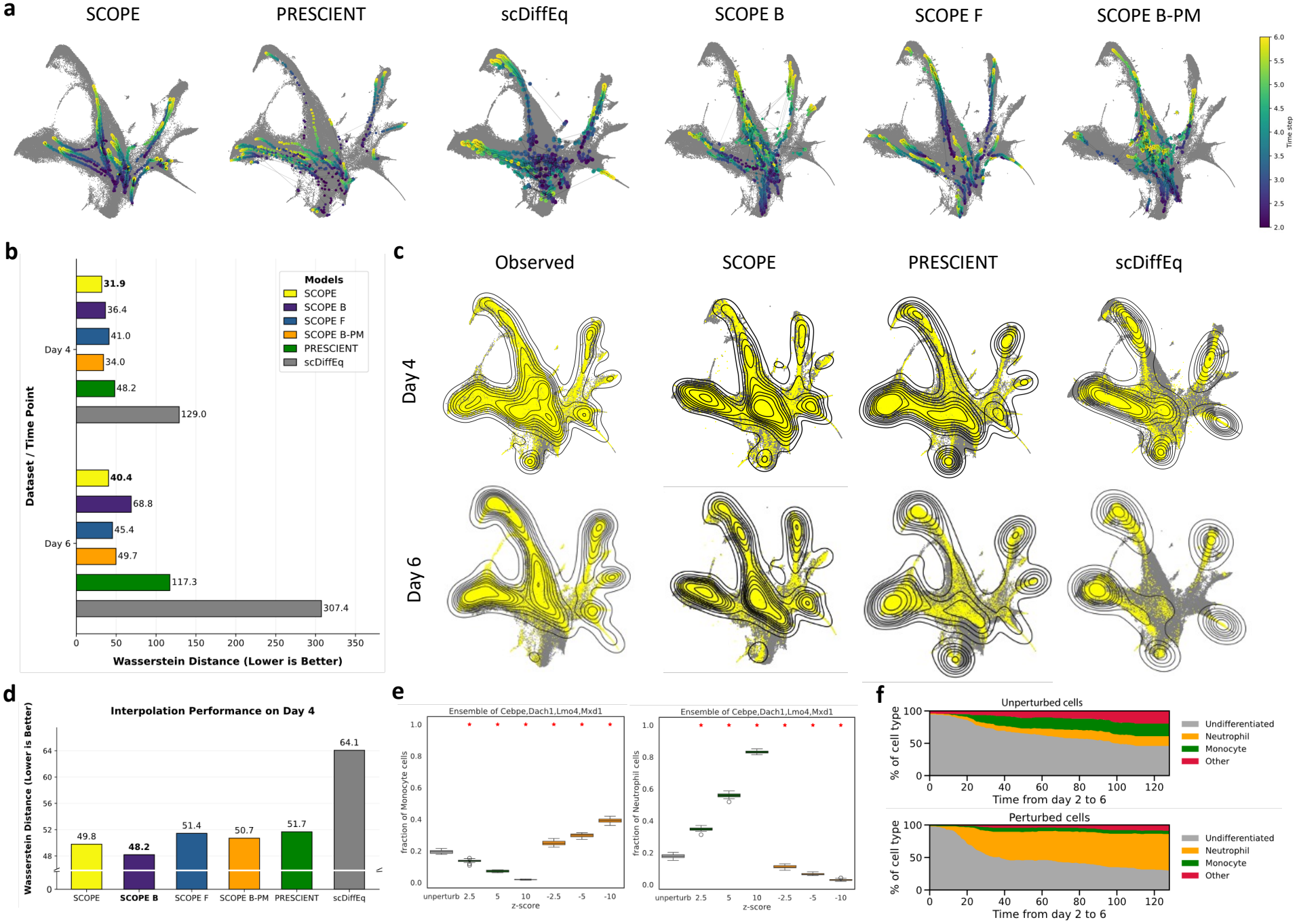
SCOPE excels at predicting cell fate and interrogating its drivers. **a** UMAP visualizations of predicted cellular trajectories from Day 2 to Day 6 generated by SCOPE, PRESCIENT, scDiffEq and SCOPE variants on the haematopoietic development data. **b** Quantitative evaluation of forecasting performance for predicting Day 4 and Day 6 from Day 2 using SCOPE, PRESCIENT, scDiffEq and SCOPE variants. Bars show the Wasserstein distance between the predicted and observed distributions. **c** UMAP visualizations of the observed populations and the predicted snapshots density at Day 4 (upper) and Day 6 (lower) using SCOPE, PRESCIENT and scDiffEq. **d** Quantitative evaluation of interpolation performance. Models were trained on Day 2 and Day 6 to predict the held-out Day 4 population using SCOPE, PRESCIENT, scDiffEq and SCOPE variants. Bars show the Wasserstein distance between the predicted and observed distributions. **e** Fraction of neutrophils and monocytes at Day 6 simulating overexpression (positive z-scores) or knockdown (negative z-scores) of a key TF ensemble in the Day 2 progenitor population. **f** Proportions of generated cell types from Day 2 to Day 6 initialized with unperturbed cells (upper) and cells with perturbation of TF upregulated (lower).

To further test the model’s robustness and ability for generalization, we adopted a more stringent interpolation challenge. In this experiment, models were trained using data from only the initial (Day 2) and final (Day 6) time points, holding out the intermediate Day 4 data entirely. The models were then tasked with interpolating the cell state distribution at the unseen Day 4. The results underscore SCOPE’s remarkable generalization capacity, and all SCOPE variants outperformed the SOTA methods (Fig. 2d and Supplementary Fig. S2). Notably, the full version of SCOPE, which adopts both the fine-tuning and pre-matching strategies, yielded a better result than when either strategy was used alone, suggesting the complementarity of their effects. Interestingly, the backbone model without any further modification, SCOPE B, achieved the best performance, yielding the lowest Wasserstein distance to the ground-truth Day 4 data. This is because the fine tuning and pre-matching are both explicitly designed to correct for unpaired training data to generate smoother, more biologically plausible trajectories. While critical for forecasting, this strong, trajectory-focused constraint appears less essential for this distributional interpolation task. The fact that all the SCOPE variants surpassed the SOTA methods confirms that our core framework learns a continuous representation of the underlying evolutionary manifold, demonstrating both power and flexibility across different predictive challenges.

Beyond demonstrating predictive accuracy, we tested whether SCOPE’s learned landscape was biologically meaningful based on perturbation experiments. We simulated the cellular response of the Day 2 progenitor cell population to the modulation of key transcription factors (TFs) by projecting the resulting trajectories forward to Day 6 to assess changes in cell fate. We focused on an ensemble of TFs including *Cebpe, Dach1, Lmo4*, and *Mxd1*, which have been identified as crucial regulators in granulopoiesis, the process that produces mature neutrophils. Both the overexpression (positive z-scores) and knockdown (negative z-scores) of this TF ensemble are simulated in a dose-dependent manner. Overexpression of the TF ensemble led to a significant and dose-dependent increase in the fraction of neutrophils at Day 6, with a corresponding decrease in the monocyte population; conversely, the simulated knockdown of these TFs resulted in a sharp decrease in the neutrophil lineage and a reciprocal increase in the fraction of monocytes (Fig. 2e-f). The results of this virtual experiment align with established biological findings^23–25^ and demonstrate that SCOPE accurately captures the known pro-neutrophil function of this regulatory module, which confirms the reliability of SCOPE for interrogating the causal drivers of cell fate decisions.

### Resolving complex topologies in human embryonic development

To rigorously evaluate SCOPE’s performance on a biological process with complex topological structure, we applied it to a challenging human embryonic development dataset^26^. The dataset contains 7,833 cells, which span 14 time points from zygote to gastrula. This task faces great challenge as the process is defined not only by a highly branched topology but also by dramatic and continuous shifts in lineage balance, where some cell populations rapidly expand while others contract (Supplementary Fig. S3).

We evaluated the generative performance of SCOPE and other competing methods, PRESCIENT, scDiffEq and NLSB^18^. SCOPE successfully identified all major developmental branches and generated smooth and continuous cellular evolutionary trajectories (Fig. 3a). However, competing methods fundamentally failed on this task, producing discontinuous and biologically nonsensical paths. Specifically, the majority of trajectories generated by PRESCIENT tended to collapse into a single lineage and exhibited impossible inter-lineage migrations during the final weeks. In the case of scDiffEq, the generated trajectories failed to align with any authentic evolutionary paths; the resulting cells appeared as intermediates between two lineages rather than following a distinct developmental route. Similarly, NLSB produced disjointed and non-smooth trajectories plagued by lineage crossover issues. Having established this general failure in the field, we dissected the contributions of our own model’s components. Our unguided baseline model (SCOPE B) struggled to capture the overall topology, only weakly identifying two primary lineages. While the subsequent fine-tuning (SCOPE F) improved the visual coherence to a certain extent, it could not correct this fundamental lack of a structural foundation. Crucially, both of these unguided models ultimately failed in the same catastrophic manner: when confronted with the complex final stages, they created biologically impossible transitions, “teleporting” cells between lineages to reconcile their flawed dynamic predictions with the ground truth data. Based on the pre-matching strategy in our framework, a coarse evolutionary graph was generated to define the primary lineage routes, providing a structural prior that can be used to guide the generative process through the most complex and unbalanced branching events (Fig. 3b). As a result, the model pre-trained with our pre-matching strategy alone (SCOPE B-PM) successfully identified all major developmental branches, demonstrating the power of the scaffold for ensuring structural integrity. However, it did so at the cost of quantitative branch balance, over-populating some lineages while leaving others sparse. Only the final, complete model (SCOPE), which synergistically combines the structural guidance of pre-matching with the refining power of fine-tuning, produced trajectories that were both structurally complete and quantitatively balanced.

**Figure 3:**
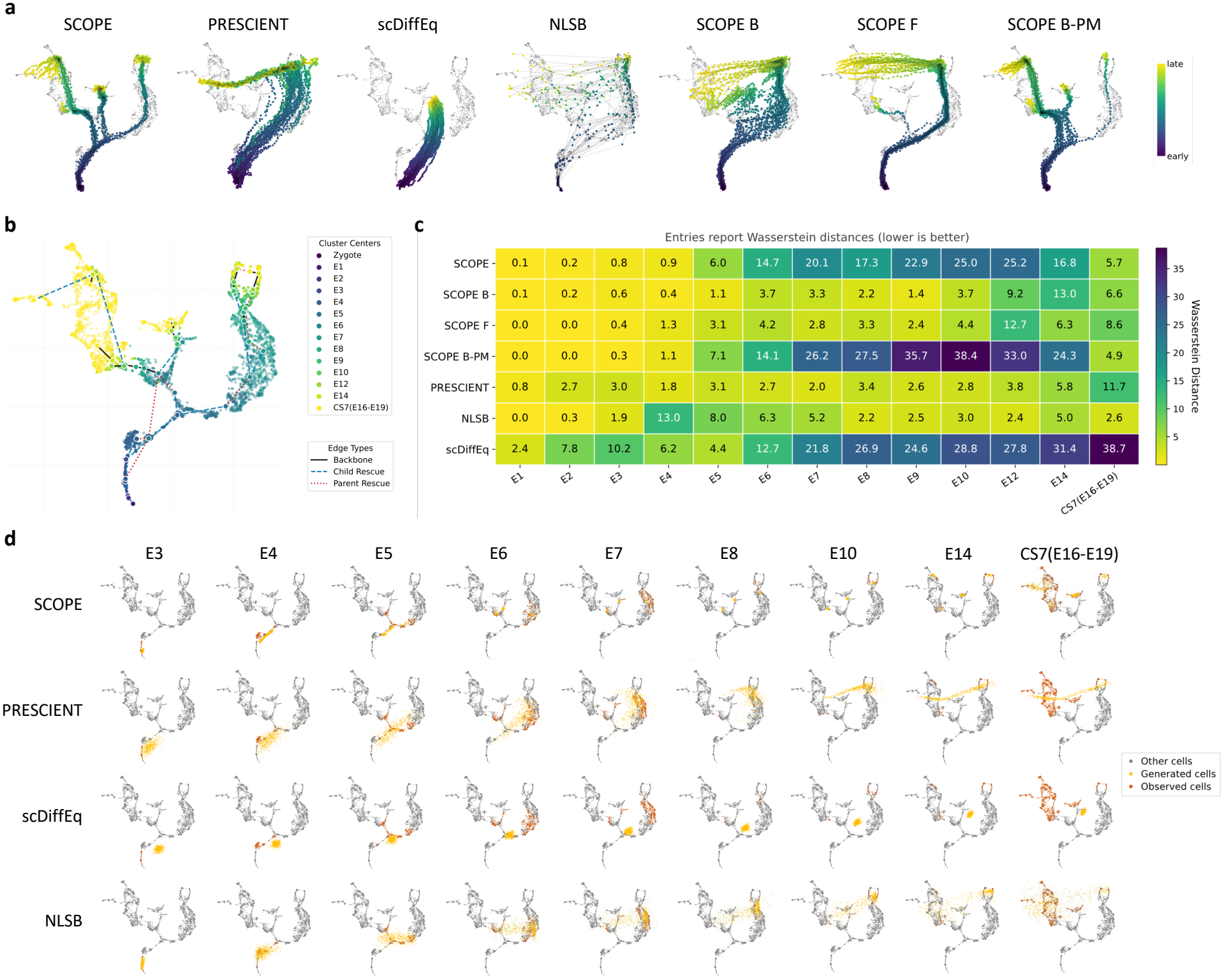
Resolving complex topologies in human embryonic development via pre-matching. **a** UMAP visualizations of generated developmental trajectories across 14 developmental time points generated by SCOPE, competing methods (PRESCIENT, scDiffEq, NLSB) and SCOPE variants (SCOPE B, SCOPE F, SCOPE F-PM). **b** UMAP visualizations of the evolutionary graph constructed from cell clusters. **c** Quantitative analysis of the accuracy-integrity trade-off using Wasserstein distance (lower is better) at each developmental time point. **d** UMAP visualizations of the ground-truth populations and the predicted snapshots at selected developmental time points using SCOPE, PRESCIENT, scDiffEq and NLSB.

Focusing on the observation time points, we visualized the generative samples (Fig. 3d and Supplementary Figs. S4-S10) and calculated their Wasserstein distances compared with real samples for all the methods (Fig. 3c). Specifically, baseline models including scDiffEq, NLSB, and PRESCIENT, deviate from the true manifold, showing mode collapse, dispersion into empty region, and degeneration into unnatural cross-lineage strings, respectively. The SCOPE variants without pre-matching guidance, including SCOPE B and SCOPE F, abandon the right lineage in the final stages, although their basic shapes are plausible in earlier stages. In contrast, the final SCOPE version enhanced by both pre-matching and fine-tuning strategies successfully maintains the overall structure by assigning weight to the dying branch. Intuitively, its generated local distributions have to intentionally deviate from the ground truth due to the continuity of evolutionary trajectories. Interestingly, PRESCIENT and NLSB achieve very low Wasserstein distances by myopically fitting the snapshots. While all SCOPE variants perform well in the stable early weeks, the unguided SCOPE B and the fine-tuned version SCOPE F accepts higher losses than the myopic models in the later complex stages, SCOPE B-PM yields higher Wasserstein distances throughout the most dynamic stages, and the final version, SCOPE, strategically accepting a controlled, moderately higher distance than the most myopic models.

The visualization and quantitative distances reveal the trade-offs and present a fundamental dilemma for any generative model: should it prioritize matching the precise cell densities at each snapshot (snapshot accuracy) or maintaining the continuity and biological plausibility of developmental paths over time (process integrity)? In this task, these two objectives are in direct conflict due to the extremely complex topologies. Existing methods focus more on the snapshot accuracy, approximating the static cell distributions at individual time points, while producing discontinuous and biologically nonsensical paths. For example, PRESCIENT and NLSB achieve very low Wasserstein distances at the cost of generating biologically nonsensical trajectories. In contrast, SCOPE aims to make a balance between the snapshot accuracy and process integrity. By constructing a coarse evolutionary graph from cell clusters as a high-level “scaffold” of plausible developmental pathways, the pre-matching strategy in our framework shows effectivity to provide a mechanism for enforcing process integrity. The unguided SCOPE B accepts higher losses than the myopic models where it attempts to maintain a more reasonable trajectory in the later complex stages. The fine-tuned version, SCOPE F, improves the lineage catching further with only a marginal increase in loss, but still fails with “teleporting” cells at the final time points. SCOPE B-PM represents another extreme trade-off by rigidly adhering to the structural prior to achieve a coherent multi-branching structure at the cost of high Wasserstein distances throughout the most dynamic stages. The final version, SCOPE, demonstrates the success of our synergistic approach. It finds the optimal balance, strategically accepting a controlled, moderately higher distance than the most myopic models in order to preserve the structural integrity dictated by the scaffold. This makes it the best model since it produces a result that is both quantitatively plausible and biologically correct.

In summary, modeling complex biological dynamics requires an adaptable training framework that can resolve the trade-off between long-range process integrity and local snapshot accuracy. The necessity for this trade-off is a direct consequence of the data’s complexity. Crucially, in the previous experiment on a dataset with a simpler, more balanced topology, the final version, SCOPE, was the top performer on both qualitative and quantitative measures, demonstrating that the model only makes a strategic sacrifice in snapshot accuracy when it is required to preserve the biological integrity of a process defined by extreme lineage contraction and expansion. The two-stage training procedure provides the necessary adaptability. The pre-matching strategy, used during pre-training, first builds the coarse scaffold to derive dynamic sample weights and guide the pairing of cells within lineage routes. The subsequent fine-tuning stage then leverages only the inherited sample weights, without the explicit pairing constraints, to refine the model’s local accuracy and population balance. This synergistic process, where a coarse structural map informs a more delicate, weighted refinement, is a key advantage over monolithic models even in the Schrödinger Bridge framework like NLSB and is what ensures our final model is both biologically correct and quantitatively precise.

### Trajectory generation from cross-sectional data with pseudotime

To validate the capability of SCOPE to learn dynamic processes from datasets lacking real-time labels, we applied it to the classic scRNA-seq dataset of mouse bone marrow myeloid progenitors^27^. This foundational dataset, generated from static snapshots of thousands of individual cells, meticulously maps a complex and multi-branched differentiation landscape from early progenitors to a variety of terminal cell fates. Despite its static nature, the well-resolved lineage structure within this dataset provides an ideal benchmark for assessing the performance of our generative model.

As this dataset does not contain temporal information, we first established the necessary dynamic framework by performing pseudotime inference via MST (Fig. 4a; Methods). This step arranged the cells along a continuous trajectory from the earliest progenitors to their most differentiated descendants, providing the evolutionary coordinates required for training SCOPE equipped with pre-matching strategy.

**Figure 4:**
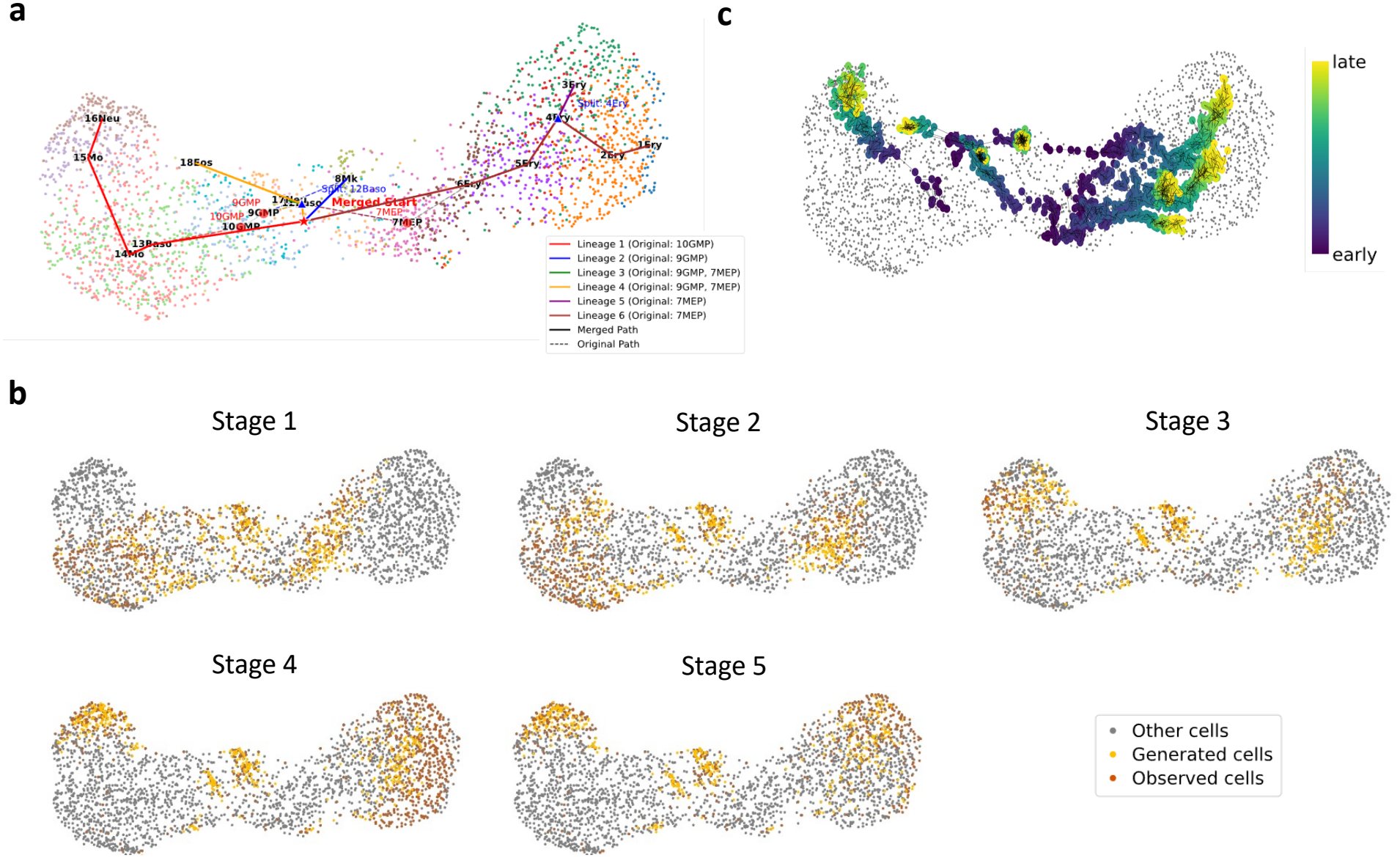
Trajectory generation from cross-sectional data by integrating pre-matching with pseudotime. **a** UMAP visualizations of the evolutionary graph (solid lines) with lineage trajectories inferred on centroids calculated on pre-defined clustering labels. **b** UMAP visualizations of the observed and generated cells by SCOPE at five discrete pseudo-time steps. **c** UMAP visualizations of trajectories simulated by SCOPE. The points are colored by simulation time step.

Leveraging this pseudotemporal framework, SCOPE successfully learned a generative model that accurately captures the dynamics of cellular differentiation. We compared the distribution of generated cells against the real data at discrete intervals along the pseudotime axis. The distributions show a high degree of overlap in the low-dimensional embedding at each stage (Fig. 4b). Compared with the backbone model (SCOPE B-PM), SCOPE demonstrated its superior performance in a long run across the differentiation stages (Supplementary Figs. S11-S12).

Beyond quantitative metrics, the biological plausibility of the model is powerfully demonstrated by visualizing the generated trajectories. As illustrated in Fig. 4c, the ten differentiation paths generated by SCOPE are not only continuous but also accurately recapitulate the key biological conclusions established in the original study^27^. The traditionally defined common myeloid progenitor (CMP) pool is highly heterogeneous, containing subpopulations already transcriptionally primed for distinct lineage commitments, and that cells do not exist in a mixed-lineage state. From a central region corresponding to early progenitors, the simulated trajectories clearly bifurcate into two dominant branches. This process perfectly mirrors the fundamental split between the myeloid and erythroid lineages, which was a key feature of the hematopoietic map^27^. The generated trajectories by SCOPE faithfully follow the underlying manifold of the real data. Specifically, paths progress towards terminal states for monocytes and neutrophils (corresponding to clusters numbered by 14-17 in Fig. 4a) on one branch, and towards the Erythrocyte lineage (clusters numbered by 1-6 in Fig. 4a) on the other. Each simulated trajectory commits to and proceeds along a single, distinct lineage path. SCOPE successfully avoids the cross-branch paths and mixed-lineage intermediates that are observed in the backbone model (Supplementary Fig. S13). This provides a dynamic representation of the “no mixed-lineage” principle^27^, demonstrating that SCOPE learned not only the direction of differentiation but also the valid, biologically coherent intermediate cell states that connect progenitors to their fates.

Collectively, this experiment demonstrates that by integrating pseudotime information derived from static trajectory inference, SCOPE can successfully learn a robust and accurate generative model of cell differentiation from snapshot scRNA-seq data. This significantly broadens the applicability of our model, enabling the study of cellular dynamics in a wide range of biological systems where time-course data is unavailable.

### SCOPE implicitly recovers ground-truth lineage relationships from CRISPR screens

To provide the most stringent validation of SCOPE, we applied SCOPE to a publicly available single-cell CRISPR screening (scCRISPR-seq) dataset of murine pro-T cells^28^. This dataset provides ground-truth lineages defined by specific gene perturbations (Fig. 5a), representing a suitable model for studying T-cell development and transformation^28^. The experiment captured the transcriptomic evolution over 14 days, with measurements at days 3, 7, and 14 (Fig. 5b). Crucially, we trained SCOPE using only the gene expression and time point information, completely withholding the CRISPR guide labels that identify the specific gene knockout in each cell from the model. This setup challenges SCOPE to learn the underlying biological processes from unpaired temporal snapshots alone.

**Figure 5:**
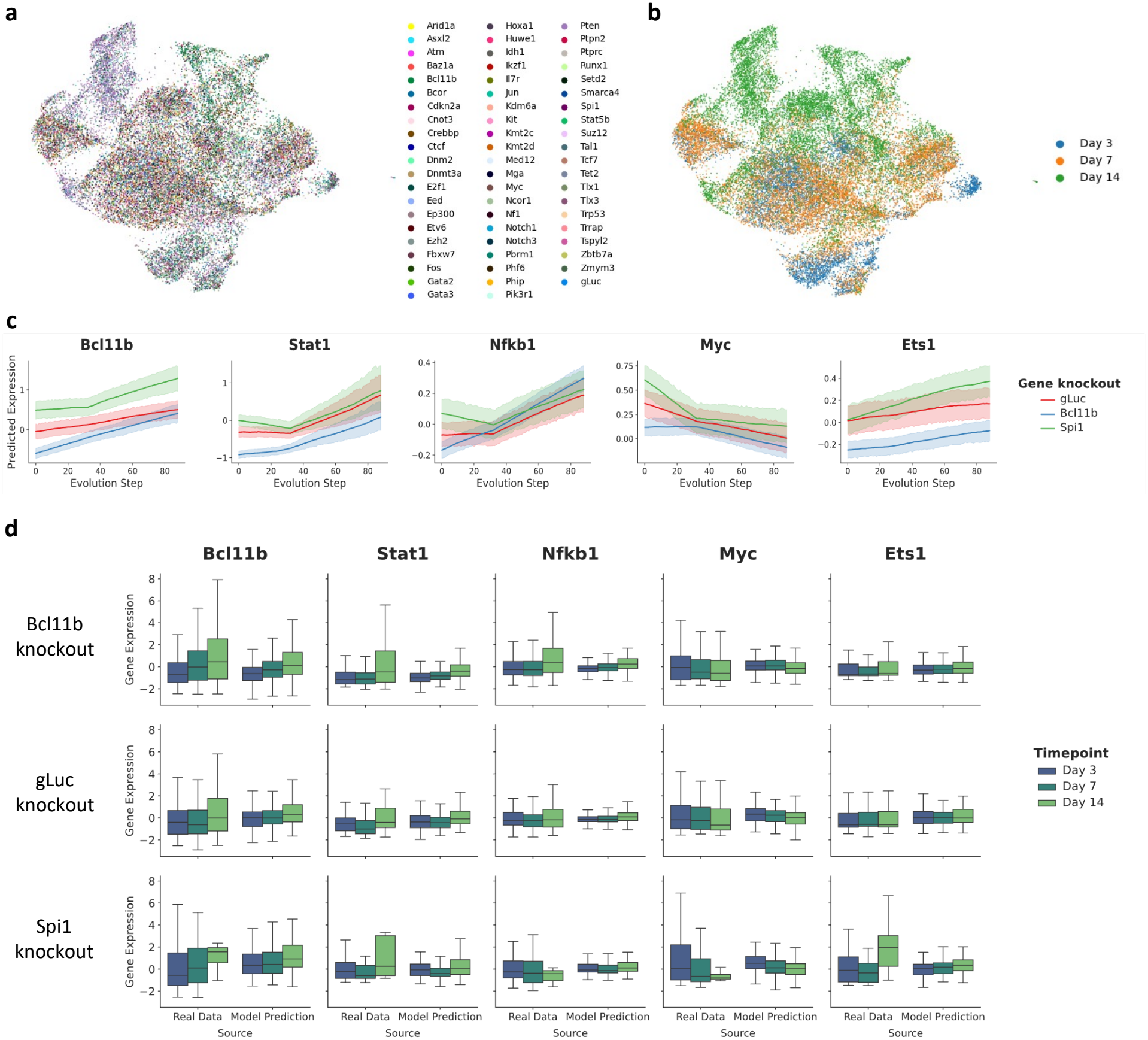
SCOPE implicitly recovers ground-truth lineage relationships from CRISPR screens. **a, b** UMAP visualizations of the single-cell CRISPR screening dataset colored by (a) the specific genetic perturbations (CRISPR gene) and (b) experimental timepoints (Day 3, 7, and 14). **c** Visualizations of generated continuous gene expression trajectories for key genes including Bcl11b, Stat1, Nfkb1, Myc, and Ets1 starting from different perturbations including Bcl11b (blue) and Spi1(green) knockouts and a control gLuc (red). Mean evolutionary trajectories generated from different initial cell populations are represented by solid lines with 95% confidence intervals reflecting the precision of predicted average paths. **d** A side-by-side comparison of gene expression distributions between the real experimental data and the model’s predictions for the same set of key genes (Bcl11b, Stat1, Nfkb1, Myc, and Ets1) at the three discrete timepoints with box plots.

After training, we tasked SCOPE with generating developmental trajectories for cells with specific gene knockouts—including the tumor suppressor *Bcl11b*, the essential gene *Spi1*, and a non-targeting control *gLuc*. As shown in the generated trajectories (Fig. 5c), SCOPE successfully learned three distinct evolutionary paths. For the *Bcl11b* knockout, which is identified as one of the strongest tumor suppressor genes in pro-T cells^28^, our model correctly predicted the upregulation of STAT and NF-*κ*B signaling pathways with the rising expression trends of *Stat1* and *Nfkb1*. Conversely, for the *Spi1* knockout, which is identified as an essential gene for pro-T cell proliferation^28^, our model accurately reproduced a significant downregulation of the *Myc* gene, precisely mirrors the observation that the *Ets1* gene, were upregulated specifically in cells with *Spil* gRNA and not in cells with any of the other perturbations^28^. This demonstrates that SCOPE can implicitly learn not only the primary effects but also the nuanced, context-dependent molecular signatures of different lineage paths.

Furthermore, to quantitatively assess the model’s accuracy, we compared the distribution of generated gene expression values against the true distributions at the observed timepoints (Fig. 5d). Focusing on the trend of the distribution’s evolution over time, the model was highly successful. For example, in *Bcl11b*-knockout cells, the model correctly predicted the upward shift of the *Stat1* and *Nfkb1* distributions from Day 3 to Day 14. Similarly, it accurately captured the downward trend of the *Myc* distribution and the upward trend of the *Ets1* distribution in *Spi1*-knockout cells, matching the real data’s dynamics. This robust alignment of dynamic trends confirms that the cell states generated by SCOPE are faithful to the real biological processes. Altogether, this experiment demonstrates that SCOPE can successfully learn and recover the underlying lineage relationships and their specific molecular dynamics from unpaired snapshot data alone, confirming its ability to uncover objective biological laws.

### SCOPE can reconstruct spatial layering trajectories of the human dorsolateral prefrontal cortex

To further demonstrate the potential generalization ability of SCOPE in capturing spatial structures, we present a layering trajectory generation task in a spatial transcriptomics dataset. We use slice 151673 in the human dorsolateral prefrontal cortex (DLPFC) dataset^29^, which is well-known for its highly distinct anatomical layering (Fig. 6a). A typical slice from this tissue consists of 7 layers including six cortical layers (Layer 1-6) and the underlying white matter (WM), where the gene expression exhibits a continuous spatial transition instead of discrete mutations. Besides, the physical displacement in space reflects the developmental history of the cells, providing a natural gold standard for validating trajectory inference, since they migrate along radial glial fibers from the inside to the outside during corticogenesis.

**Figure 6:**
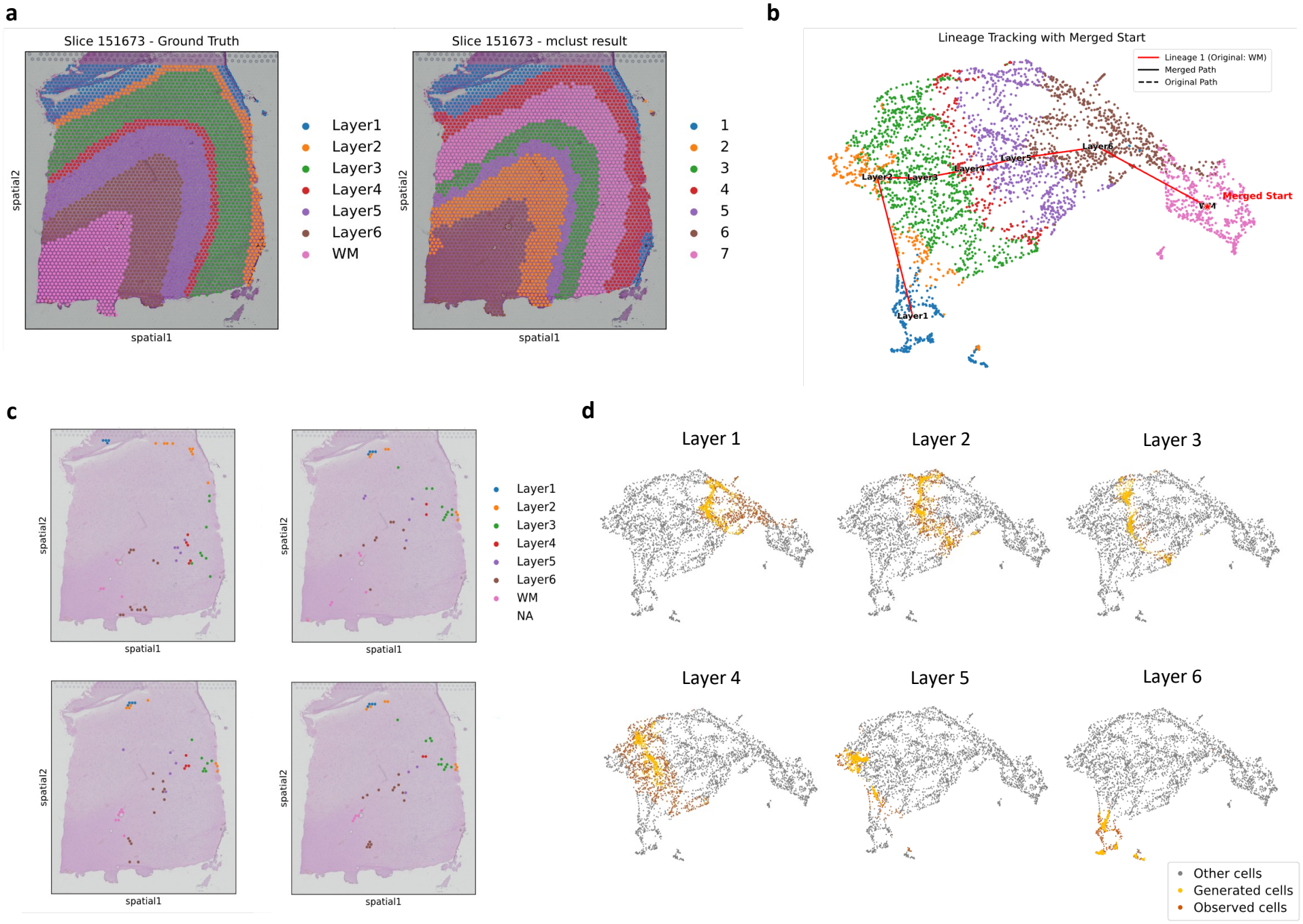
SCOPE reconstructed spatial layering trajectories of the human dorsolateral prefrontal cortex. **a** Spatial visualization of the human DLPFC slice 151673, displaying the ground-truth anatomical layers including Layer 1 to 6 and WM (left), alongside the spatial clustering results by STAGATE (right). **b** UMAP visualizations of the inferred evolutionary graph and lineage trajectory starting from WM and traversing through different cortical clusters. **c** Spatil visualization of individual continuous evolutionary trajectories generated by SCOPE. Each point on the generated path is associated with an anatomical layer in the physical space using a K-nearest neighbors (K=3) mapping strategy. **d** UMAP visualizations of the observed cell states (orange) and generated cell states (yellow) using SCOPE across discrete cortical layers.

In the preprocessing phase, we adopted a two-step strategy to establish the spatial framework for trajectory inference. First, we employed STAGATE^30^ for dimensionality reduction, which effectively integrates gene expression profiles with spatial coordinates to capture tissue architecture. Next, we performed mclust on the low-dimensional STAGATE representations, partitioning the tissue into seven distinct spatial domains. These clusters demonstrated strong spatial coherence and aligned well with the known anatomical layering of the DLPFC, allowing us to annotate them as Layer 1 to Layer 6 and WM, respectively (Fig. 6a). With the WM cluster identified as the developmental origin, SCOPE was trained to generate continuous evolutionary paths traversing the different cortical layers (Fig. 6b).

To intuitively evaluate generative performance of SCOPE, we introduce a label mapping strategy based on KNN (*K* = 3) to associate each point on the generated path with anatomical layers in the ground truth physical space (Fig. 6c). We observe that the trajectories generated by SCOPE follow the biological sequence from white matter to the deep cortical layers, and then to the superficial cortical layers, except for Layer 1 which is limited by physical boundaries. In addition to accurately recover discrete cell states (Fig. 6d), SCOPE reconstructs the developmental dynamics due to its explicit modeling of velocity fields, and therefore effectively learns the underlying continuous manifold that governs both developmental evolution and spatial organization. The congruence between the predicted paths and the true anatomical layering confirms the robustness of SCOPE in handling spatial transcriptomics data and the accuracy when reconstructing complex hierarchical structures beyond standard temporal datasets.

## Discussion

A fundamental challenge in single-cell biology has been to reconstruct individual cell histories from discrete temporal snapshots. Motivated by this, a generative model trained solely on unpaired expression data, SCOPE, is designed for learning the intrinsic trends of cellular evolution by formulating it as a general version of Schrödinger Bridge problem. The two-stage training procedure allows SCOPE to utilize a pre-matching strategy during pre-training to incorporate guiding information from a clustering-based evolutionary graph to avoid producing discontinuous and biologically nonsensical paths and to attain the fine-grained correspondence between individual cellular states by the refining power of the fine-tuning stage. This design makes SCOPE a combination of most mainstream methods including static trajectory inferences, deep generative models and optimal transports.

In systems of extreme biological complexity, we suggest that a critical trade-off emerges between snapshot accuracy and process integrity. Classical models trained minimizing Wasserstein distances can produce implausible trajectories, implying the danger of ignoring process integrity. SCOPE’s pre-matching strategy resolves this at the cost of slight immediate quantitative loss. This strategy is a key advantage which makes SCOPE an adaptable framework that can be calibrated by biological prior knowledge.

Our results validate SCOPE’s superiority of high-fidelity generations and predictions of cellular trajectories and future population landscapes. In addition to recapitulating the observed data, SCOPE also has the power to interpolate cell states across held-out time points due to an explicit modeling of the underlying dynamics. Crucially, we demonstrated that it is possible for SCOPE to implicitly recover ground-truth lineage relationships as it can recover the gene dynamics driven by specific genetic perturbations in a CRISPR screen. By coupling with pseudotime, SCOPE extends its utility to the vast repositories of cross-sectional scRNA-seq data lacking physical time labels. Furthermore, SCOPE can generate dynamics preserving spatial and developmental context in its application to spatial transcriptomics. Collectively, these results ensure that SCOPE, as an all-in-one generative framework, can serve as a distinct alternative to mainstream trajectory inference methods. While SCOPE represents a significant advance, we acknowledge its limitations. First, the model’s performance may depend on the sampling density of the time points; very sparse or irregularly sampled data could pose a challenge. Future work could explore methods to explicitly model this uncertainty. Second, the current implementation relies on an evolution graph-based pre-matching for highly complex topologies, which may require some domain expertise. Developing a fully unsupervised method to handle such structures remains an important future direction. Finally, while the model’s predictions align with biological reality, the underlying vector field, often parameterized by a deep neural network, can be a ‘black box’. Future efforts will focus on interpreting this vector field to extract explicit, human-readable biological rules and gene regulatory networks that drive differentiation.

In conclusion, SCOPE provides a powerful computational microscope for viewing the continuous process of cellular evolution from discrete data. By generating plausible and verifiable cell histories, it paves the way for a more dynamic and causal understanding of development and disease. Looking forward, we envision such generative models becoming central tools in predictive biology, enabling the design of therapeutic interventions that can precisely steer cell fates towards desired outcomes.

## Materials and Methods

### Modeling Cellular Differentiation with Multi-stage Schrödinger Bridge

The Schrödinger Bridge (SB) addresses the problem of how to evolve or transport one probability distribution to another, particularly when paired samples between the two are unavailable. Consider having two configurations of particles, representing an initial distribution *π*_0_ and a final distribution *π*_1_, and the task is to find the most “natural” or “effortless” (in a probabilistic sense) stochastic process that connects them^17^. The SB achieves this by finding a path measure ℙ^∗^ (a probability distribution over trajectories) over the space of all continuous trajectories *C*([0, 1]) = *C*([0, 1], ℝ^*d*^), that minimizes the KL divergence with respect to a reference random process (typically a scaled Brownian motion), under the constraint that the process must match *π*_0_ at the start time and *π*_1_ at the end time. The problem is defined as^19^:

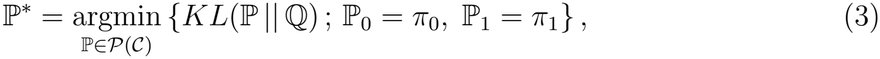

where *KL*(ℙ || ℚ) denotes the Kullback-Leibler divergence between ℙ and a reference path measure ℚ, which is induced by a scaled Brownian motion 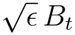, where *ϵ >* 0 is a regularization parameter. The marginal constraints enforce that ℙ_0_ and ℙ_1_ match the observed distributions *π*_0_ and *π*_1_, respectively. This is essentially a dynamic version of Entropic Optimal Transport (EOT)^31^, leveraging concepts of iterative refinement similar to those in denoising diffusion models to determine this optimal probabilistic path between the two distributions^32^.

The multi-stage Schrödinger Bridge (Multi-SB) is a generalization of the typical SB by introducing mid observations during the evolution. It is an entropy-regularized optimal transport framework that seeks to learn stochastic dynamics connecting a sequence of observed distributions over time, without requiring paired measurements of individual cells across these states. This generalization allows us to leverage all available temporal information directly and incorporate varying diffusion intensities *ϵ*(*t*) to improve the realism and flexibility of the simulated cell differentiation process. See Section 1.1-1.2 in Supplementary Information for more details.

### Model Training and Implementation

The raw counts data from scRNA-seq dataset is first normalized and log-transformed, and then reduced in dimensionality using PCA. The low-dimensional data is served as the input data for each distribution, *π*_*i*_, *i* = 0, 1, …, *m*. We consider both the forward (*π*_0_ → *π*_*m*_) and backward (*π*_*m*_ → *π*_0_) processes and concurrently train the corresponding vector fields by 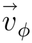 and 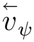. The vetor fields are parameterized using deep neural networks conditioned on time *t* ∈ [*t*_0_, *t*_*m*_] using multi-layer perceptron (MLP) with residual connections.

The model was trained by minimizing a loss function that encourages the learned SDE to match the properties of a reference Brownian bridge connecting sampled cell states among *π*_*i*_, *i* = 0, 1, …, *m*. For a given batch of inputs 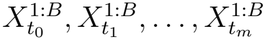 and timesteps *τ* ∼Unif([*t*_0_, *t*_*m*_])^⊗*B*^, we conduct interpolatation

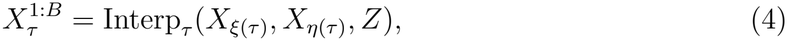

where *B* is the batch size, *ξ*(*t*) = sup{*s* ∈ {*t*_0_, *t*_2_, …, *t*_*m*−1_}; *s < t*} is the nearest past observed time point, *η*(*t*) = inf{*s* ∈ {*t*_1_, *t*_2_, …, *t*_*m*_}; *s > t*} is the nearest future observed time point, and *Z* ∼ *N*(0, I_*d*_)^⊗*B*^. The interpolation function is defined by

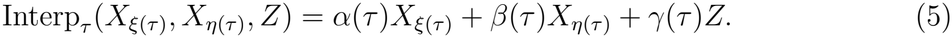

where

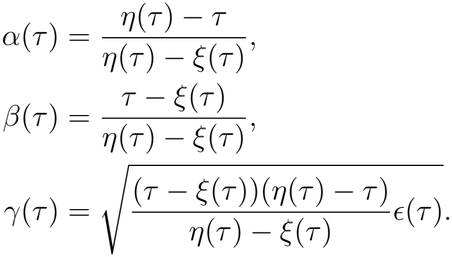

Specifically, the training iteratively updates the parameters *ϕ* and *ψ* of the neural networks by taking gradient steps on the loss:

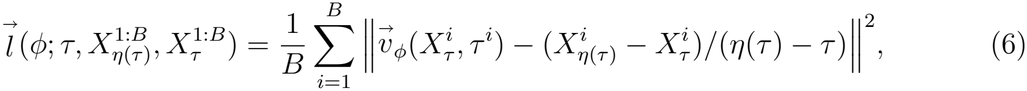

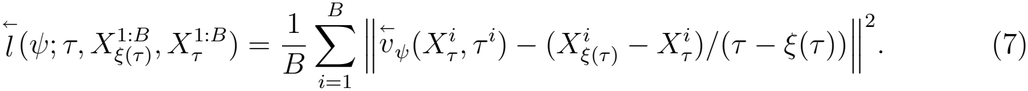

The training procedure followed the two-stage process^19^. The initial pre-training phase uses samples directly from *π*_0_, *π*_1_, …, *π*_*m*_ to establish a base bridge model, in which *X*_*τ*_ are interpolated between random matched or pre-matched samples. In the fine-tuning stage, training samples for the loss function are generated by simulating SDEs. For the forward model, instead of directly sample *X*_*ξ*(*τ*)_ and *X*_*η*(*τ*)_ from the data, we simulate the data using a time-inverse SDE. Specifically, we randomly select a future time point *ζ* which is uniformly distributed on {*t*_*j*_|*t*_*j*_ ≥ *η*(*τ*), *j* = 1, …, *m*}, and sample the end points *X*_*ζ*_ from the data. Then the nearest past point 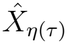 and future point 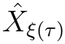 are simulated by the stop-gradient version of the backward model from the same *X*_*ζ*_, and used for interpolating the state *X*_*τ*_ . Similarly, for the backward model, a standard forward-time SDE is simulated, initialized from a randomly selected past time point. Therefore, we can find that the only difference between the two phases of the training procedure is the computation of *X*_*τ*_ . In the pre-training phase the forward and backward models are trained separately while in the fine-tuning phase they interact with each other via the interpolation *X*_*τ*_ to guarantee the mitigation of error accumulation^19^.

Once trained, the model 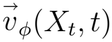 can simulate evolutionary trajectories by evolving samples from *π*_0_, and the learned dynamics can be analyzed to infer gene expression changes and intermediate cellular states along the modeled evolutionary paths. See Section 1.3 in Supplementary Information for more details.

### Pre-matching Strategy for Guiding Model Training

To address training challenges posed by datasets with complex branching trajectories, significant population imbalances, or the absence of time-series labels, we introduce an optional pre-matching strategy. This preparatory step aims to construct an evolutionary graph from single-cell cluster data, from which a structured and representative set of developmental paths can be derived. The resulting weighted trajectories serve as a high-quality prior to guide the sampling process for a primary generative model, thereby enhancing its ability to learn rare but biologically significant lineages. Our methodology is designed to be adaptable for both time-series and static datasets.

### Evolutionary Graph Construction

For datasets with time information, we conduct clustering for each time point {*t*_0_, …, *t*_*m*−1_}, and obtain all the cluster centroids. We denote the *j*-th cluster centroid at time *t*_*i*_ as {*c*_*i,j*_}. The evolutionary graph is constructed by inferring transitions between cluster centroids {*c*_*i,j*_} at time *t*_*i*_ and {*c*_*i*+1,*k*_} at *t*_*i*+1_. To ensure robustness against noise and sampling artifacts, we employ a two-phase strategy. First, a high-confidence backbone of the graph is established by identifying reciprocal best hits, where an edge connects a pair of clusters (*t*_*i*_, *j*) and (*t*_*i*+1_, *k*) only if each is the nearest neighbor of the other based on Euclidean distance. Second, to guarantee the inclusion of all cell states and preserve potentially rare lineages, an iterative rescue process connects any remaining “orphan” nodes. Unconnected “child” clusters at *t*_*i*+1_ are linked to their single closest parent at *t*_*i*_, and likewise, unconnected “parent” clusters at *t*_*i*_ are linked to their closest child at *t*_*i*+1_.

For static datasets without time labels, we infer a sequential structure and assign pseudotime through a multi-step procedure. Inspired by Street *et al*.^7^ we begin by constructing a minimum spanning tree (MST) with Prim’s algorithm^33,34^ on all cluster centroids, using pairwise Euclidean distances to define a scaffold of the underlying developmental manifold. Lineages are then identified by tracing all possible paths on the MST that originate from pre-defined root clusters and terminate at leaf nodes (nodes with degree 1). To handle multiple, closely-related start states, lineages sharing an identical downstream trajectory are consolidated under a single conceptual identifier, Merged Start. Subsequently, a uniform sequential structure is imposed by padding all traced lineages to a common maximum length by repeating their terminal cluster. This step establishes a discrete pseudotime axis (*t* = 0, 1, …, *T* ). Finally, a directed evolutionary graph is explicitly formed, where each node is a unique tuple of its (pseudotime, cluster_identity) and directed edges connect nodes at consecutive time steps, i.e., (*t, j*) → (*t* + 1, *k*). See Section 1.4.1 in Supplementary Information for more details.

### Graph Simplification via Node Merging

To correct for potential over-clustering that can produce artifactual parallel paths, a known challenge in trajectory inference^8^, we implement an iterative node merging procedure. This approach, which is conceptually related to agglomerative clustering^35^ and graph simplification, merges nodes based on a set of criteria. Two nodes, *c*_*A*_ and *c*_*B*_, residing at the same time point (or pseudotime) are merged into a new meta-node, *c*_merged_, if they satisfy all the following criteria simultaneously. (1) Spatial Proximity. Their Euclidean distance is below a defined threshold, *d*(*c*_*A*_, *c*_*B*_) *< ϵ*_merge_. (2) Topological Similarity. The Jaccard similarity of their respective parent (*P*) and child (*C*) node sets must exceed a threshold *θ*_topo_^36^:

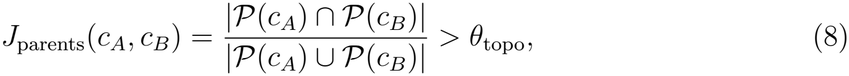

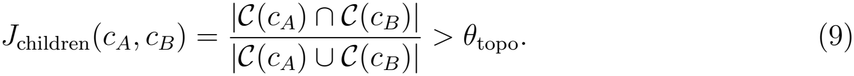

The centroid of the new meta-node is calculated as the population-weighted average of the original centroids:

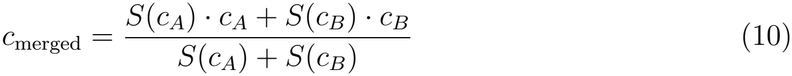

This process simplifies the graph topology by consolidating biologically coherent cell states into single nodes. See Section 1.4.2 in Supplementary Information for more details.

### Path Enumeration and Weighting for Training Guidance

With the finalized graph, we enumerate a comprehensive set of candidate trajectories using a depth-first search (DFS) to find all valid paths *P*_*i*_ of a specified length. To guide the training process effectively, each path is assigned a sampling weight. First, a base weight is calculated as the sum of the effective population sizes 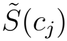 of all clusters constituting the path:

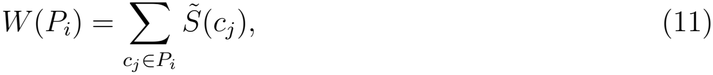

Where 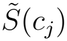 incorporates a topological degree penalty to the raw population size, preventing highly connected states from dominating the sampling distribution. This base weight is then refined using a regularization strategy inspired by the effective number of samples (ENOS) framework^37^, which re-balances the weights to prevent high-population paths from dominating the sampling landscape:

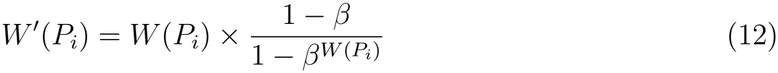

where *β* ∈ [0, 1) is a hyperparameter controlling the degree of regularization. Finally, to ensure the preservation of rare terminal states, these weights are hierarchically calibrated against the regularized target capacities of their respective endpoints and normalized to sum to unity, yielding a final weighted set of candidate trajectories, {(*P*_*i*_, *W*_final_(*P*_*i*_))}. This structured output can then be used to guide the sampling or fine-tuning of a downstream model, ensuring a balanced exploration of all identified developmental pathways. To be precise this scaffold is used to derive dynamic sample weights and to guide the pairing of cells within those routes during the pre-training stage. Subsequently, the fine-tuning stage leverages only the inherited sample weights, without the explicit pairing constraints from the graph, to refine the model’s local accuracy. See Section 1.4.3-1.4.4 in Supplementary Information for more details.

### Setting of the diffusion coefficient

In the model setting (1), the diffusion coefficient *ϵ*(*t*) is considered as a hyperparameter. For computational simplicity and correspondence with the theory^19^, we assume *ϵ*(*s*) *>* 0 is piecewise constant across different time intervals:

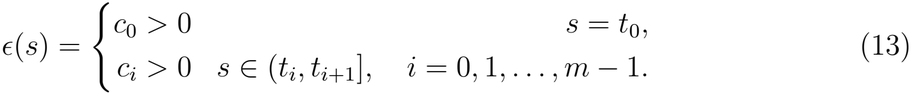

Notice that it is tricky to set a whole piecewise constant function when there are more than two observed time points. Therefore, we propose a simple approach by estimating the change of variances to set up a reference

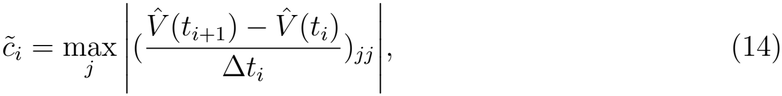

Where 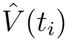 is the estimation of the covariance matrix *V* (*t*_*i*_). Then we introduce a modification

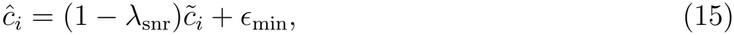

where *λ*_snr_ ∈ (0, 1) is the signal-to-noise ratio (SNR), i.e., the ratio of the change of variances caused by drifts, which model the intrinsic cellular dynamics; and *ϵ*_min_ *>* 0 is the minimum diffusion coefficient to avoid vanishing. Now the setting up for a whole function is reduced to two scalar hyperparameters. Thus we can get the setting of *ϵ*(*t*):

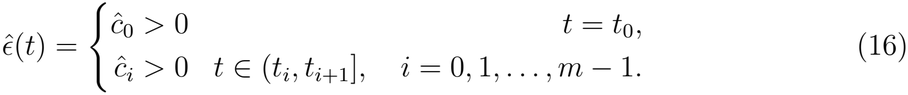

See Section 1.5 in Supplementary Information for more details.

### SCOPE network architecture

The SCOPE network architecture is provided in Supplementary Fig. S16. The model’s flexibility is primarily determined by two hyperparameters: the hidden size and the number of residual blocks. A multi-layer perceptron (MLP) generates a time embedding from the current and nearest past observation times. This embedding is then repeatedly integrated with the gene expression data within each residual block via Style Adaptive Layer Normalization (SALN). All activation functions in the network are Leaky ReLUs.

Hyperparameters for all experiments are set as follows. A constant learning rate of 0.001 was used across all datasets. The MLP for time embedding is a one-hidden-layer network with 16 hidden dimensions and 32 output dimensions. The model input was the top 50 principal components (PCs), except for the human embryonic development dataset which used a 2-dimensional UMAP embedding. A hidden size of 128 and 4 residual blocks served as a default configuration, which was reduced for datasets with smaller input dimensions. The total number of fine-tuning epochs was set to match the number of pre-training epochs required for convergence. Fine-tuning is performed in cycles of alternating optimization between the forward and backward models; the total epochs are thus presented as the product of these cycles and the epochs per cycle. The number of alternating optimization cycles was increased for datasets with more complex topologies, such as those with highly divergent or numerous lineage branches. Early stopping was used to prevent overfitting but was omitted for datasets that exhibited particularly slow convergence. The setting of hyperparameters are given in Supplementary Table S1.

### Computational Performance and Scalability Analysis

Here we present a comprehensive analysis of the computational resource requirements for various stages of the workflow, measuring scalability against the number of input cells. Each task is evaluated on three metrics: CPU Memory Scaling (GB, green plots), GPU Memory Scaling (GB, red plots), and Time Scaling (seconds, blue plots). All experiments were conducted on a laptop equipped with an 11th Gen Intel® Core™ i7-11800H CPU @ 2.30GHz and an NVIDIA GeForce RTX 3070 Laptop GPU.

SCOPE’s training covers four distinct scenarios: backbone training (the standard pre-training phase), backbone training without Pre-matching (pre-training without the data pre-matching step), fine Tuning (The standard fine-tuning phase) and fine Tuning without Pre-matching (Fine-tuning without the data pre-matching step). Across all four training scenarios, the execution time shows a consistent and near-linear increase with the number of cells, which indicates excellent computational efficiency and robust scalability (Supplementary Fig. S17). The CPU and GPU memory consumption also scales with the increasing data size, showing some variability but generally following an upward trend.

Then we evaluate the scalability of ancillary data processing and post-training generation tasks. The analyzed tasks include clustering, evolution graph constructing, backbone mode generation and fine tuned mode generation. Similar to the training phase, the execution time for these processes demonstrates strong linear scalability (Supplementary Fig. S18). The associated CPU and GPU memory usage also increases predictably with the workload, confirming that the entire computational pipeline is efficient and scalable for larger datasets.

### Preprocessing of datasets

The scRNA-seq dataset of mouse bone marrow hematopoietic stem cells. This dataset consists of hematopoietic progenitor cells sampled across three distinct time points (days 2, 4, and 6). Following the preprocessing pipeline outlined by Yeo et al.^15^, the normalized gene expression data was acquired from the authors’ [public repository](https://github.com/AllonKleinLab/paper-data/tree/af842ce) (commit: `af842ce`). To process the data, we utilized the [spring_helper](https://github.com/AllonKleinLab/SPRING_dev/tree/a37bbd0) utility script from the official SPRING toolkit (commit: `a37bbd0`) to filter for highly variable genes and explicitly exclude genes correlated with the cell cycle. This filtering yielded a subset of 2,447 genes. The resulting expression matrix was then standardized (Z-score scaled) and projected onto 50 principal components (PCs) via PCA, which served as the direct lower-dimensional input for our modeling framework.

The human embryonic development dataset. Our analysis was performed directly on the two-dimensional UMAP coordinates. Prior to model training, two data preparation steps were performed to ensure the dataset’s integrity and robustness. First, to account for terminal cell fates not present in the final embryonic disc (e.g., extra-embryonic tissues like the placenta), cells corresponding to these lineages were duplicated from the penultimate time point to the final one, ensuring all trajectories had a defined endpoint. Second, to counteract high variance in sparsely populated stages, we oversampled time points with fewer than 500 cells to meet this minimum threshold, providing a more balanced dataset for training the generative models.

The scRNA-seq dataset of mouse bone marrow myeloid progenitors. We exclude the relatively isolated 11DC and `19Lymph` cell clusters from the dataset. The gene expression matrix was then library-size normalized to a total count of 10^4^ per cell and subsequently log-transformed. Next, the top 2,000 highly variable genes were identified by Scanpy. The resulting expression matrix was then projected onto 50 PCs via PCA and were input into our modeling framework.

The scCRISPR-seq dataset of murine pro-T cells. We used the processed scCRISPR-seq dataset in GSE222378. The normalized data was projected onto 50 PCs via PCA and were used as input for our modeling framework.

The human DLPFC dataset. The dataset consists of 12 human DLPFC tissue sections profiled using the 10x Genomics Visium platform. For each section, spatial spots without annotated cortical regions were first removed. We then identified the top 3,000 highly variable genes implemented in Scanpy. Gene expression counts were normalized to a total count of 10^4^ per spot and subsequently log-transformed. A spatial KNN graph (k=6) was constructed to incorporate spatial information. We then applied STAGATE to jointly integrate gene expression profiles and spatial neighborhood information and obtain a low-dimensional representation for each spot. The resulting STAGATE embeddings were used as the direct input to our modeling framework.

## Data Availability

The datasets analyzed to benchmark and validate the performance of SCOPE are publicly available from the following sources:

- **Mouse bone marrow hematopoietic stem cells** (Weinreb et al.^22^): The lineage tracing dataset used to investigate cell fate decisions is available via the authors’ [GitHub repository](https://github.com/AllonKleinLab/paper-data/blob/master/Lineage_tracing_on_transcriptional_landscapes_links_state_to_fate_during_differentiation/README.md).
- **Human embryonic development** (Zhao et al.^26^): The human embryonic development dataset used to evaluate complex topological structures can be downloaded from the Petropoulos-Lanner Labs portal.
- **Mouse bone marrow myeloid progenitors** (Paul et al.^27^): The classic scRNA-seq dataset lacking real-time labels is accessible in the NCBI Gene Expression Omnibus (GEO) under accession code GSE72857.
- **Murine pro-T cells scCRISPR-seq** (Meyers et al.^28^): The single-cell CRISPR screening dataset used for stringent validation is available in GEO under accession code GSE222378.
- **Human dorsolateral prefrontal cortex (DLPFC) spatial transcriptomics** (Maynard et al.^29^): The processed spatial data (including slice 151673) used for the layering trajectory generation task is publicly accessible via the Spatial Omics DataBase (SODB) portal at https://gene.ai.tencent.com/SpatialOmics/data?dataID=227.

## Code Availability

The source code for SCOPE is available on GitHub at https://github.com/1257813194/SCOPE.

## Ethics declaration

Not applicable.

## Author contributions

Y.L., Z.Y. and J.M. conceived and designed the study. Y.L., J.Z., Y.C. and J.M. developed the methodology and implemented the computational framework. Y.L., J.Z., Y.C. and S.D. performed the experiments and analyzed the data. Y.L., J.Z., Y.C. and J.M. contributed to data processing and interpretation of the results. Z.Y. and J.M. supervised the study. Y.L. wrote the initial draft of the manuscript. All authors reviewed and revised the manuscript and approved the final version.

