## Supplementary Information for "SCOPE: A generative model for decoding cellular evolution from unpaired single-cell transcriptomic snapshots via Schrödinger Bridge"

[1]KLATASDS-MOE, School of Statistics, East China Normal University, Shanghai 200062, China
[2]Academy of Statistics and Interdisciplinary Sciences, East China Normal University, Shanghai 200062, China
[*]Corresponding authors: zyu@stat.ecnu.edu.cn, jsming@fem.ecnu.edu.cn


#### 1 Supplementary Notes

##### 1.1 Modeling the Latent Dynamics of Cellular Differentiation via Multi-Stage Schrödinger Bridge

We model cellular differentiation as a stochastic process $X_t$ governed by a stochastic differential equation (SDE):

$$\mathrm{d}X_t = v(X_t, t)\,dt + \sqrt{\epsilon(t)}\,\mathrm{d}B_t, \tag{1}$$

where, $X_t \in \mathbb{R}^d$ represents the latent state of a cell (e.g., in PCA space) at time $t$, $v(X_t, t)$ is a drift vector field that captures the instantaneous trend of the process, $\epsilon(t)$ is a time-dependent diffusion coefficient, and $B_t$ denotes a standard multidimensional Brownian motion. The distribution (path measure) of the stochastic process $X_t$ is denoted by $\mathbb{P}$, and its marginal distribution at time $t$ is $\mathbb{P}_t(x) = P(X_t = x)$.

Our goal is to estimate the drift term $v(X_t, t)$ and, based on that estimate, build a generative model capable of predicting the future fate of a cell given its initial state. However, this task is inherently ill-posed due to data limitations: observations are available only at a few discrete, unpaired time points. Traditional methods that do not explicitly approximate optimal transport (OT) maps may generate inaccurate individual trajectories.

To address these challenges, we reformulate the estimation task as a *Multi-stage Schrödinger Bridge* (Multi-SB) problem—an entropy-regularized optimal transport framework that seeks to learn stochastic dynamics connecting a sequence of observed distributions over time.

Following De Bortoli *et al.*[1], the classical Schrödinger Bridge (SB) problem aims to find an optimal path measure $\mathbb{P}^*$ over the space of all continuous trajectories $\mathcal{C}([0,1]) = C([0,1], \mathbb{R}^d)$, defined as:

$$\mathbb{P}^* = \underset{\mathbb{P} \in \mathcal{P}(\mathcal{C})}{\operatorname{argmin}} \left\{ KL(\mathbb{P} \,||\, \mathbb{Q})\,;\, \mathbb{P}_0 = \pi_0,\ \mathbb{P}_1 = \pi_1 \right\}, \tag{2}$$

were, $KL(\mathbb{P} \,||\, \mathbb{Q})$ denotes the Kullback-Leibler divergence between $\mathbb{P}$ and a reference path measure $\mathbb{Q}$, which is induced by a scaled Brownian motion $\sqrt{\epsilon}\, B_t$, where $\epsilon > 0$ is a regularization parameter. The marginal constraints enforce that $\mathbb{P}_0$ and $\mathbb{P}_1$ match the observed distributions $\pi_0$ and $\pi_1$, respectively.

To incorporate multiple observed time points, we generalize the classical SB to the *Multi-stage Schrödinger Bridge* (Multi-SB) framework. The $m$-stage Multi-SB problem is defined as:

$$\mathbb{P}^* = \underset{\mathbb{P} \in \mathcal{P}(\mathcal{C}([t_0, t_m]))}{\operatorname{argmin}} \left\{ KL(\mathbb{P} \,||\, \mathbb{Q})\,;\, \mathbb{P}_{t_i} = \pi_i,\ i = 0, 1, \ldots, m \right\}, \tag{3}$$

were, $t_0, t_1, \ldots, t_m$ are the observed time points, and $\mathcal{C}([t_0, t_m]) = C([t_0, t_m], \mathbb{R}^d)$ denotes the space of continuous trajectories over the full time interval. The reference path measure $\mathbb{Q}$ is induced by a scaled Brownian motion $Y_t = Y_{t_0} + \int_{t_0}^{t} \sqrt{\epsilon(s)}\ \mathrm{d}B_s$. Here w.l.o.g. we set $Y_{t_0} \sim \mathcal{N}(0, \mathbf{1})$ and $\epsilon(s) > 0$ a piecewise constant across different time intervals:

$$\epsilon(s) = \begin{cases} c_0 > 0 & \hfill s = t_0, \\ c_i > 0 & s \in (t_i, t_{i+1}], \quad i = 0, 1, \ldots, m-1. \end{cases} \tag{4}$$

The marginal constraints $\mathbb{P}_{t_i} = \pi_i$ ensure that the learned dynamics align with the empirical distributions at all observed time points.

This generalization allows us to leverage all available temporal information directly and incorporate varying diffusion intensities $\epsilon(t)$, improving the realism and flexibility of the simulated cell differentiation process.

#### 1.2 Reciprocal and Markov projection

The solution of SB problem builds upon the concepts of reciprocal and Markov projections[2,3]. More formally, these are defined as follows[1]:

**Definition 1.1** (Reciprocal Projection[1])**.** *A path measure* $\mathbb{P} \in \mathcal{P}(\mathcal{C})$ *is in the reciprocal class* $\mathcal{R}(\mathbb{Q})$ *of a reference path measure* $\mathbb{Q}$ *if* $\mathbb{P} = \mathbb{P}_{0,1}\mathbb{Q}_{|0,1}$*. This means that the conditional distribution of a path given its endpoints* $(X_0, X_1)$ *is identical under* $\mathbb{P}$ *and* $\mathbb{Q}$*. The reciprocal projection of any* $\mathbb{P} \in \mathcal{P}(\mathcal{C})$ *onto this class is defined as:*

$$\textit{proj}_{\mathcal{R}(\mathbb{Q})}(\mathbb{P}) = \mathbb{P}_{0,1}\mathbb{Q}_{|0,1}.$$

*Here,* $\mathbb{P}_{0,1}$ *is the joint marginal distribution of the endpoints under* $\mathbb{P}$*, and* $\mathbb{Q}_{|0,1}$ *is the distribution of the path of* $\mathbb{Q}$ *conditioned on its endpoints. Typically,* $\mathbb{Q}_{|0,1}$ *represents a scaled Brownian bridge if* $\mathbb{Q}$ *is a scaled Brownian motion.*

**Definition 1.2** (Markov Projection[1])**.** *Assume that the reference measure $\mathbb{Q}$ is induced by $(\sqrt{\epsilon}B_t)_{t\in[0,1]}$ for some $\epsilon > 0$, where $(B_t)_{t\geq 0}$ is a d-dimensional Brownian motion. For any path measure $\mathbb{P} \in \mathcal{R}(\mathbb{Q})$ (i.e., $\mathbb{P}$ is in the reciprocal class of $\mathbb{Q}$), its Markovian projection, denoted $\mathbb{M} = proj_{\mathcal{M}}(\mathbb{P})$, is the path measure induced by the diffusion process $(X_t^*)_{t\in[0,1]}$ satisfying:*

$$dX_t^* = v^*(X_t^*, t)\mathrm{d}t + \sqrt{\epsilon}\mathrm{d}B_t, \tag{5}$$

$$X_0^* \sim \mathbb{P}_0, \tag{6}$$

*where the drift $v^*(x_t, t)$ is given by:*

$$v^*(x_t, t) = \frac{\mathbb{E}_{\mathbb{P}_{1|t}}[X_1|X_t = x_t] - x_t}{1 - t} \quad \textit{for } t \in [0, 1).$$

*An important property of the Markovian projection is that it preserves the time marginals of $\mathbb{P}$, i.e., $\mathbb{M}_t = \mathbb{P}_t$ for all $t \in [0, 1]$[2,4].*

The Iterative Markovian Fitting (IMF) procedure, and its practical implementation Diffusion Schrödinger Bridge Matching (DSBM)[2,3], form a basis for the new algorithm. IMF defines a sequence of path measures starting from an initial guess (e.g., independent endpoints interpolated by a Brownian bridge) and iteratively applying Markov and reciprocal projections.

$$\hat{\mathbb{P}}^0 = (\pi_0 \otimes \pi_1)\mathbb{Q}_{|0,1}, \hat{\mathbb{P}}^{n+1} = \mathrm{proj}_{\mathcal{R}}(\mathrm{proj}_{\mathcal{M}}(\hat{\mathbb{P}}^n))$$

This sequence converges to the SB[2,3].

To achieve the goal of solving Multi-SB, we generalize the concepts of Markov and reciprocal projections.

**Definition 1.3** (Multi-stage Reciprocal Projection)**.** *Let $t_0 < t_1, \ldots, t_m$ be fixed time points. A path measure $\mathbb{P} \in \mathcal{P}(\mathcal{C}([t_0, t_m]))$ is in the reciprocal class $\mathcal{R}(\mathbb{Q})$ of a reference path measure $\mathbb{Q}$ if $\mathbb{P} = \mathbb{P}_{t_0,t_1,\ldots,t_m}\mathbb{Q}_{|t_0,t_1,\ldots,t_m}$. The reciprocal projection of any $\mathbb{P} \in \mathcal{P}(\mathcal{C}([t_0, t_m]))$ onto this class is defined as:*

$$proj_{\mathcal{R}(\mathbb{Q})}(\mathbb{P}) = \mathbb{P}_{t_0,t_1,\ldots,t_m}\mathbb{Q}_{|t_0,t_1,\ldots,t_m}.$$

*Here, $\mathbb{P}_{t_0,t_1,\ldots,t_m}$ is the joint marginal distribution of the fixed time points under $\mathbb{P}$, and $\mathbb{Q}_{|t_0,t_1,\ldots,t_m}$ is the distribution of the path of $\mathbb{Q}$ conditioned on the fixed time points.*

Similarly, $\mathbb{Q}_{|t_0,t_1,\ldots,t_m}$ represents a scaled Multi-stage Brownian bridge (a sequence of independent Brownian bridges).

Recall $Y_t = Y_{t_0} + \int_{t_0}^{t} \sqrt{\epsilon(s)}\ \mathrm{d}B_s$, where $\epsilon(s)$ is defined by (4) and $\{B_s\}_{s\geq 0}$ is a standard Brownian motion, typically with $B_{t_0} = 0$.

The conditional distribution of the process $Y_s$, given these values $Y_{t_0} = y_0, \ldots, Y_{t_m} = y_m$, can be understood as a sequence of independent, scaled Brownian bridges. Specifically, for any time interval $[t_i, t_{i+1}]$ (where $0 \leq i < m$), $\epsilon(s)$ takes a constant value $c_i$ for $s \in (t_i, t_{i+1})$ (as per its definition in (4), noting that

$c_i$ is the coefficient for the interval $(t_i, t_{i+1}]$). The process $\{Y_s : t_i \leq s \leq t_{i+1}\}$, conditional on $Y_{t_i} = y_i$ and $Y_{t_{i+1}} = y_{i+1}$, behaves as a scaled Brownian bridge.

For any specific time $t$ such that $t_i < t < t_{i+1}$, the conditional distribution of $Y_t$ given $Y_{t_i} = y_i$ and $Y_{t_{i+1}} = y_{i+1}$ is a normal distribution. The conditional mean $E[Y_t|Y_{t_i} = y_i, Y_{t_{i+1}} = y_{i+1}]$ is given by linear interpolation:

$$E[Y_t|Y_{t_i} = y_i, Y_{t_{i+1}} = y_{i+1}] = y_i + \frac{t - t_i}{t_{i+1} - t_i}(y_{i+1} - y_i)$$

The conditional variance $Var(Y_t|Y_{t_i} = y_i, Y_{t_{i+1}} = y_{i+1})$ is:

$$Var(Y_t|Y_{t_i} = y_i, Y_{t_{i+1}} = y_{i+1}) = c_i \frac{(t - t_i)(t_{i+1} - t)}{t_{i+1} - t_i}$$

Note that for $t \in (t_i, t_{i+1})$, $\epsilon(t) = c_i$. Thus, the conditional distribution of $Y_t$ for $t \in (t_i, t_{i+1})$ is:

$$Y_t|(Y_{t_i} = y_i, Y_{t_{i+1}} = y_{i+1}) \sim N\left(y_i + \frac{t - t_i}{t_{i+1} - t_i}(y_{i+1} - y_i),\ c_i \frac{(t - t_i)(t_{i+1} - t)}{t_{i+1} - t_i}\right)$$

If $t = t_k$ for some $k \in \{0, 1, \ldots, m\}$, then $Y_{t_k} = y_k$ with probability 1 (i.e., its conditional distribution is a Dirac delta function centered at $y_k$), as these are the conditioned values. The processes in different intervals $(t_i, t_{i+1})$ and $(t_j, t_{j+1})$ for $i \neq j$ are conditionally independent given the values at the specified time points $y_0, y_1, \ldots, y_m$.

**Definition 1.4** (Multi-stage Markov Projection)**.** *Assume that the reference measure $\mathbb{Q}$ is induced by a scaled Brownian motion $Y_t = Y_{t_0} + \int_{t_0}^{t} \sqrt{\epsilon(s)}\ \mathrm{d}B_s$, where $Y_{t_0} \sim \mathcal{N}(0, \mathbf{1})$ and $\epsilon(s) > 0$ is defined by (4). Define $\eta(t) = \inf\{s \in \{t_1, t_2, \ldots, t_m\}; s > t\}$ For any path measure $\mathbb{P} \in \mathcal{R}(\mathbb{Q})$ (i.e., $\mathbb{P}$ is in the reciprocal class of $\mathbb{Q}$), its Markovian projection, denoted $\mathbb{M} = proj_{\mathcal{M}}(\mathbb{P})$, is the path measure induced by the diffusion process $(X_t^*)_{t \in [t_0, t_m]}$ satisfying:*

$$dX_t^* = v^*(X_t^*, t)\mathrm{d}t + \sqrt{\epsilon(t)}\mathrm{d}B_t, \tag{7}$$

$$X_0^* \sim \mathbb{P}_0, \tag{8}$$

*where the drift $v^*(x_t, t)$ is given by:*

$$v^*(x_t, t) = \frac{\mathbb{E}_{\mathbb{P}_{\eta(t)|t}}[X_{\eta(t)}|X_t = x_t] - x_t}{\eta(t) - t} \quad \textit{for } t \in [t_0, t_m).$$

Define

$$\hat{\mathbb{P}}^0 = (\pi_0 \otimes \pi_1 \otimes \ldots \otimes \pi_m)\mathbb{Q}_{|t_0, t_1, \ldots, t_m}, \hat{\mathbb{P}}^{n+1} = \mathrm{proj}_{\mathcal{R}}(\mathrm{proj}_{\mathcal{M}}(\hat{\mathbb{P}}^n)),$$

which is the generalization of traditional IMF. One might find that for each IMF step, we need to apply (Multi-stage) Markov Projection by fitting the conditional expectation. It leads to unacceptable waste of computaional resources due to the repeating training of the model. Instead of applying IMF, we choose the faster $\alpha$-IMF[1]:

$$\hat{\mathbb{P}}^{n+1} = (1-\alpha)\hat{\mathbb{P}}^{n} + \alpha \mathrm{proj}_{\mathcal{R}}(\mathrm{proj}_{\mathcal{M}}(\hat{\mathbb{P}}^{n})), \tag{9}$$

where $\hat{\mathbb{P}}^0$ remains the same. In $\alpha$-IMF, $\alpha$ can be considered as the learning rate. Therefore, for each iteration, we do not train the model till convergence. Instead, we just apply a single step of gradient descent. The implementation will be detailed later.

#### 1.3 Solving the Multi-SB problem by $\alpha$-IMF

Following De Bortoli *et al.*[1], for any drift $v : \mathbb{R}^d \times [0,1] \to \mathbb{R}^d$, we write $v_t(\cdot) = v(\cdot, t), \mathcal{I} = \{t_0, \ldots, t_m\}$ and introduce the loss function

$$\begin{aligned}
\mathcal{L}(v, \mathbb{P}) &= \int_{t_0}^{t_m} \mathcal{L}_t(v_t, \mathbb{P}) \mathrm{d}t \\
&= \int_{t_0}^{t_m} \int_{(\mathbb{R}^d)^{m+1}} \left\| v_t(x_t) - \frac{x_{\eta(t)} - x_t}{\eta(t) - t} \right\|^2 \mathrm{d}\mathbb{P}_{\mathcal{I}} \mathrm{d}\mathbb{Q}_{t|\mathcal{I}} \mathrm{d}t.
\end{aligned} \tag{10}$$

The loss function is constructed based on the definition of conditional expectation. To circumvent the error accumulation issue, we can consider a bidirectional procedure[1], in which a forward and a backward model are trained simultaneously. By defining $\xi(t) = \sup\{s \in \{t_0, t_2, \ldots, t_{m-1}\}; s < t\}$ we mordify the loss function (10):

$$\begin{aligned}
\mathcal{L}_t(\overrightarrow{v}_t, \overleftarrow{v}_t, \overrightarrow{\mathbb{P}}, \overleftarrow{\mathbb{P}}) = &\int_{(\mathbb{R}^d)^{m+1}} \left\| \overrightarrow{v}_t(x_t) - \frac{x_{\eta(t)} - x_t}{\eta(t) - t} \right\|^2 \mathrm{d}\overleftarrow{\mathbb{P}}_{\mathcal{I}} \, \mathrm{d}\mathbb{Q}_{t|\mathcal{I}}. \\
+ &\int_{(\mathbb{R}^d)^{m+1}} \left\| \overleftarrow{v}_t(x_t) - \frac{x_{\xi(t)} - x_t}{t - \xi(t)} \right\|^2 \mathrm{d}\overrightarrow{\mathbb{P}}_{\mathcal{I}} \, \mathrm{d}\mathbb{Q}_{t|\mathcal{I}}.
\end{aligned} \tag{11}$$

Based on the forward and backward difts, the forward path measure $\mathbb{P}_{\overrightarrow{v}}$ and the backward path measure $\mathbb{P}_{\overleftarrow{v}}$ can be defined associated with $(X_t)_{t \in [t_0, t_m]}$ and $(W_{t_m + t_0 - t})_{t \in [t_0, t_m]}$ respectively, which are defined by forward and backward SDEs

$$(\text{fwd}) : \mathrm{d}X_t = \overrightarrow{v}_t(X_t)\mathrm{d}t + \sqrt{\epsilon(t)}\mathrm{d}B_t, X_{t_0} \sim \pi_0 \tag{12}$$

$$(\text{bwd}) : \mathrm{d}W_t = \overleftarrow{v}_t(W_t)\mathrm{d}t + \sqrt{\epsilon(t)}\mathrm{d}B_t, W_{t_m} \sim \pi_m \tag{13}$$

For the practical implementation, we parameterize the drifts by $\overrightarrow{v}_\phi$ and $\overleftarrow{v}_\psi$. First we pretrain a bridge matching model so that for $t \in [t_0, t_m]$ and $x \in \mathbb{R}^d$, $\overrightarrow{v}_\phi(x, t) = \overrightarrow{v}_{t,\phi}(x)$ and $\overleftarrow{v}_\psi(x, t) = \overleftarrow{v}_{t,\psi}(x)$ are good estimations of $(\mathbb{E}_{\hat{\mathbb{P}}^0}[X_{\eta(t)} | X_t = x] - x)/(\eta(t) - t)$ and $(\mathbb{E}_{\hat{\mathbb{P}}^0}[X_{\xi(t)} | X_t = x] - x)/(t - \xi(t))$ respectively, where $\hat{\mathbb{P}}^0 = (\pi_0 \otimes \pi_1 \otimes \ldots \otimes \pi_m)\mathbb{Q}_{|t_0, t_1, \ldots, t_m}$, which is a random matching between observed timepoints. Then, we perform the update:

$$\phi \leftarrow \phi - \alpha \boldsymbol{\nabla}_{\phi} L(\phi, \psi, \mathbb{P}_{\bar{\phi}}, \mathbb{P}_{\bar{\psi}}) \tag{14}$$

$$\psi \leftarrow \psi - \alpha \boldsymbol{\nabla}_{\psi} L(\phi, \psi, \mathbb{P}_{\bar{\phi}}, \mathbb{P}_{\bar{\psi}}), \tag{15}$$

where $L(\phi, \psi, \mathbb{P}_{\bar{\phi}}, \mathbb{P}_{\bar{\psi}}) = \int_{t_0}^{t_m} \mathcal{L}_t(\overrightarrow{v}_{t,\phi}, \overleftarrow{v}_{t,\psi}, \mathbb{P}_{\bar{\phi}}, \mathbb{P}_{\bar{\psi}}) \mathrm{d}t$, $\mathbb{P}_{\bar{\phi}}$ and $\mathbb{P}_{\bar{\psi}}$ is a stop-gradient version of $\mathbb{P}_{\overrightarrow{v}_{\phi}}$ and $\mathbb{P}_{\overleftarrow{v}_{\psi}}$ respectively.

Now we introduce the parametric batched version of loss functions for implementation. First we specify the operation noted by $\mathrm{Interp}_t$ corresponding to sampling from $\mathbb{Q}_{t|t_0,t_1,\ldots,t_m}$

$$\begin{aligned} &\mathrm{Interp}_t(X_{\xi(t)}, X_{\eta(t)}, Z) \\ =&\frac{\eta(t) - t}{\eta(t) - \xi(t)} X_{\xi(t)} + \frac{t - \xi(t)}{\eta(t) - \xi(t)} X_{\eta(t)} + \sqrt{\frac{(t - \xi(t))(\eta(t) - t)}{\eta(t) - \xi(t)} \epsilon(t)} Z \end{aligned} \tag{16}$$

Given a batch of input trajectories $X_{t_0}^{1:B}, \ldots, X_{t_m}^{1:B}$, , we first sample random timesteps $\tau \sim \mathrm{Unif}([t_0, t_m])^{\otimes B}$. We then generate a stochastically interpolated batch $X_{\tau}^{1:B}$. The interpolation is defined differently for the pre-training and fine-tuning stages, as detailed later. The empirical forward and backward losses are then computed as:

$$\overrightarrow{l}(\phi; \tau, X_{\eta(\tau)}^{1:B}, X_{\tau}^{1:B}) = \frac{1}{B} \sum_{i=1}^{B} \left\| \overrightarrow{v}_{\phi}(X_{\tau}^i, \tau^i) - (X_{\eta(\tau)}^i - X_{\tau}^i)/(\eta(\tau) - \tau) \right\|^2, \tag{17}$$

$$\overleftarrow{l}(\psi; \tau, X_{\xi(\tau)}^{1:B}, X_{\tau}^{1:B}) = \frac{1}{B} \sum_{i=1}^{B} \left\| \overleftarrow{v}_{\psi}(X_{\tau}^i, \tau^i) - (X_{\xi(\tau)}^i - X_{\tau}^i)/(\tau - \xi(\tau)) \right\|^2, \tag{18}$$

In the pre-training stage, the interpolation is direct: $X_{\tau}^{1:B} = \mathrm{Interp}_{\tau}(X_{\xi(\tau)}^{1:B}, X_{\eta(\tau)}^{1:B}, Z)$ where $Z \sim \mathcal{N}(0, \mathrm{Id})^{\otimes B}$ is a standard Gaussian noise term. While for the fine-tuning stage, the calculation will be a little tricky. In the fine-tuning stage, the process is more involved, requiring the estimation of endpoints by solving the corresponding SDE:

- **For the forward model**, we estimate the boundary states $\hat{X}_{\xi(\tau)}^{1:B}$ and $\hat{X}_{\eta(\tau)}^{1:B}$ by integrating the backward SDE (13) via the Euler-Maruyama method. The trajectory is initialized from a future observation $X_{\zeta_{\mathrm{fwd}}}^{1:B}$, where the timepoint $\zeta_{\mathrm{fwd}}^i$ is sampled uniformly from the subsequent observations, i.e., $\zeta_{\mathrm{fwd}}^i \sim \mathrm{Unif}(\{t_j \mid t_j \geq \eta(\tau^i), j = 1, \ldots, m\})$. The interpolated state is given by

  $$X_{\tau}^{1:B} = \mathrm{Interp}_{\tau}(\hat{X}_{\xi(\tau)}^{1:B}, \hat{X}_{\eta(\tau)}^{1:B}, Z),$$

  and the corresponding loss function becomes

  $$\overrightarrow{l}(\phi; \tau, \hat{X}_{\eta(\tau)}^{1:B}, X_{\tau}^{1:B}).$$

- **For the backward model**, we analogously estimate the states $\hat{X}^{1:B}_{\xi(\tau)}$ and $\hat{X}^{1:B}_{\eta(\tau)}$ by integrating the forward SDE (12). In this case, the SDE is initialized from a past observation $X^{1:B}_{\zeta_{\text{bwd}}}$, where $\zeta^i_{\text{bwd}}$ is drawn from preceding timepoints: $\zeta^i_{\text{bwd}} \sim \text{Unif}(\{t_j \mid t_j \leq \xi(\tau^i), j = 1, \ldots, m\})$. The final interpolation remains

  $$X^{1:B}_{\tau} = \text{Interp}_{\tau}(\hat{X}^{1:B}_{\xi(\tau)}, \hat{X}^{1:B}_{\eta(\tau)}, Z),$$

  leading to the loss function

  $$\overleftarrow{l}(\psi; \tau, \hat{X}^{1:B}_{\xi(\tau)}, X^{1:B}_{\tau}).$$

This modified procedure for solving the Multi-SB problem is summarized in Algorithm 1. For practical application to real-world datasets, we ensure a stable procedure by employing alternating optimization cycles rather than updating the forward and backward models simultaneously at each fine-tuning step, as suggested by[1].

#### 1.4 Algorithmic Details for Evolutionary Graph Construction and Path Sampling

This section provides the rigorous mathematical definitions and implementation details for the pre-matching strategy introduced in Section **??** of the main text.

##### 1.4.1 Distance Metric and Graph Construction

For each pair of cluster centroids $(c_{i,j}, c_{i+1,k})$ across adjacent time points $t_i$ and $t_{i+1}$, the dissimilarity is measured using the Euclidean distance:

$$d(c_{i,j}, c_{i+1,k}) = \|c_{i,j} - c_{i+1,k}\|_2 \tag{19}$$

To ensure structural stability and the inclusion of all observed cell states, we infer transitions using a two-phase strategy:

- **Phase 1: Backbone Construction.** We establish a high-confidence skeleton by identifying reciprocal best hits. A directed edge labeled `backbone` is created from $c_{i,j}$ to $c_{i+1,k}$ if and only if they are mutually the nearest neighbors across the time interval:

  $$j = \arg\min_{j'} d(c_{i,j'}, c_{i+1,k}) \tag{20}$$

  $$k = \arg\min_{k'} d(c_{i,j}, c_{i+1,k'}) \tag{21}$$

- **Phase 2: Iterative Rescue.** To integrate “orphan” clusters missing from the backbone, we execute a directed rescue process:

**Algorithm 1** $\alpha$-Diffusion Schrödinger Bridge Matching

**Input:** Datasets $\{\pi_0, \pi_1, \ldots, \pi_1\}$, observation times $\{t_0, t_1, \ldots, t_m\}$, entropic regularisation $\epsilon(t)$, number of pretraining $N_{\text{pretraining}}$, number of fine-tuning cycles $C_{\text{finetuning}}$, number of fine-tuning in each cycle $N_{\text{finetuning}}$, batch size $B$ and half batch size $b = B/2$, initial parameters $\phi$ and $\psi$

- **for** $n \in \{1, \ldots, N_{\text{pretraining}}\}$ **do**
  - Sample $(X_{t_0}, X_{t_1}, \ldots, X_{t_m}) \sim (\pi_0 \otimes \pi_1 \otimes \ldots \otimes \pi_m)^{\otimes B}$
  - Sample $t \sim \text{Unif}([0, 1])^{\otimes B}$ and $Z \sim \mathcal{N}(0, \text{Id})^{\otimes B}$ and compute $X_t = \text{Interp}_t(X_{t_0}, X_{t_1}, \ldots, X_{t_m}, Z)$
  - Update parameters $\phi$ and $\psi$ respectively with a gradient step on $\frac{1}{2}\left[\overrightarrow{l}(\phi; t, X^{1:b}_{\eta(t)}, X^{1:b}_t) + \overleftarrow{l}(\psi; t, X^{b+1:B}_{\xi(t)}, X^{b+1:B}_t)\right]$
- **end for**
- **for** $c \in \{1, \ldots, C_{\text{finetuning}}\}$ **do**
  - **for** $n \in \{1, \ldots, N_{\text{finetuning}}\}$ **do**
    - Sample $(X_{t_0}, X_{t_1}, \ldots, X_{t_m}) \sim (\pi_0 \otimes \pi_1 \otimes \ldots \otimes \pi_m)^{\otimes B}$ and $\zeta_{\text{fwd}}$ where $\zeta^i_{\text{fwd}} \sim \text{Unif}(\{t_j | t_j \geq \eta(\tau^i), j = 1, \ldots, m\})$
    - Sample $\hat{X}_{\xi(\tau)}$ and $\hat{X}_{\eta(\tau)}$ solving backward SDE (13) starting from the future sample $X_{\zeta_{\text{fwd}}}$
    - Sample noise $Z \sim \mathcal{N}(0, \text{Id})^{\otimes b}$ and compute the interpolation $X_\tau = \text{Interp}_\tau(\hat{X}_{\xi(\tau)}, \hat{X}_{\eta(\tau)}, Z)$
    - Update parameter $\phi$ with a gradient step on $\overrightarrow{l}(\phi; t, \hat{X}_{\eta(\tau)}, X_\tau)$
  - **end for**
  - **for** $n \in \{1, \ldots, N_{\text{finetuning}}\}$ **do**
    - Sample $(X_{t_0}, X_{t_1}, \ldots, X_{t_m}) \sim (\pi_0 \otimes \pi_1 \otimes \ldots \otimes \pi_m)^{\otimes B}$ and $\zeta_{\text{bwd}}$ where $\zeta^i_{\text{bwd}} \sim \text{Unif}(\{t_j | t_j \leq \xi(\tau^i), j = 1, \ldots, m\})$
    - Sample $\hat{X}_{\xi(\tau)}$ and $\hat{X}_{\eta(\tau)}$ solving forward SDE (12) starting from the past sample $X_{\zeta_{\text{bwd}}}$
    - Sample noise $Z \sim \mathcal{N}(0, \text{Id})^{\otimes b}$ and compute the interpolation $X_\tau = \text{Interp}_\tau(\hat{X}_{\xi(\tau)}, \hat{X}_{\eta(\tau)}, Z)$
    - Update parameter $\psi$ with a gradient step on $\overleftarrow{l}(\psi; t, \hat{X}_{\xi(\tau)}, X_\tau)$
  - **end for**
- **end for**

**Output:** $(\phi, \psi)$ parameters of the finetuned model

1. *Child-Initiated Rescue:* Unconnected “child” clusters $c_{i+1,k}$ are linked from their single nearest “parent” $c^*_{i,j} = \arg\min_{c_{i,j}} d(c_{i,j}, c_{i+1,k})$. This edge is labeled `rescue_child`.

2. *Parent-Initiated Rescue:* Any “parent” cluster $c_{i,j}$ lacking outgoing edges is linked to its nearest “child” $c^*_{i+1,k} = \arg\min_{c_{i+1,k}} d(c_{i,j}, c_{i+1,k})$. This edge, labeled `rescue_parent`, explicitly prevents the artificial termination of sparsely sampled or transient lineages.

##### 1.4.2 Graph Simplification via Node Merging

To correct for potential over-clustering that produces artifactual parallel paths, nodes sharing similar spatial and topological properties are consolidated. As defined in the main text, nodes $c_A$ and $c_B$ at the same time point are merged into a meta-node $c_{\text{merged}}$ if their Euclidean distance is below $\epsilon_{\text{merge}}$ and their parent/child Jaccard similarities exceed $\theta_{\text{topo}}$. Upon merging, the population size of the meta-node becomes the sum of the original populations $S(c_A)+S(c_B)$, and its centroid is calculated as their population-weighted average. Crucially, all incoming and outgoing edges from $c_A$ and $c_B$ are rewired to $c_{\text{merged}}$, and any duplicate connections arising from this rewiring are simplified into single edges.

##### 1.4.3 Endpoint-Centric Path Weighting

After graph simplification, we enumerate all valid trajectories $P_i$ of a specified length using Depth-First Search (DFS). We introduce a hierarchical, endpoint-centric weighting scheme:

- **Stage 1: Degree-Penalized Holistic Weight.** For each path $P_i$, a base weight is computed. To prevent densely connected hub states from dominating the paths, the structural contribution of each node $c_j$ is penalized by its local topological connectivity:

$$W_{\text{base}}(P_i) = \sum_{c_j \in P_i} \frac{S(c_j)}{\max(1, \deg_{\text{in}}(c_j)) \times \max(1, \deg_{\text{out}}(c_j))} \tag{22}$$

  where $\deg_{\text{in}}$ and $\deg_{\text{out}}$ denote the in-degree and out-degree of the node, respectively.

- **Stage 2: Endpoint Regularization.** Paths are grouped by their terminal endpoint $E_k$. To guarantee the representation of rare developmental fates, the target global weight $T(E_k)$ for each endpoint is determined by applying the Effective Number of Samples (ENOS) regularization framework to its inherent population size $S(E_k)$. Subsequently, for the subset of paths terminating at $E_k$, we apply the same ENOS regularization to their base holistic weights to yield a local probability distribution $\tilde{W}_{\text{local}}(P_i)$:

$$W'_{\text{local}}(P_i) = W_{\text{base}}(P_i) \times \frac{1 - \beta}{1 - \beta^{W_{\text{base}}(P_i)}} \tag{23}$$

where $\beta \in [0, 1)$ is the regularization hyperparameter. These weights are normalized within the subset such that $\sum_{P_i \to E_k} \tilde{W}_{\text{local}}(P_i) = 1$. The final global sampling weight for path $P_i$ is:

$$W_{\text{final}}(P_i) = T(E_k) \times \tilde{W}_{\text{local}}(P_i) \tag{24}$$

##### 1.4.4 Minibatch Sampling Implementation

The derived global weights $\{W_{\text{final}}(P_i)\}$ uniformly govern the data sampling process across both the pre-training and fine-tuning stages. We parameterize a weighted random sampler to draw valid paths with replacement, proportional to $W_{\text{final}}(P_i)$, and dynamically instantiate them with real single-cell profiles from the corresponding clusters.

The only distinction between the two stages lies in data utilization. During pre-training, the entire instantiated sequence is utilized to learn the global developmental trajectory. During the fine-tuning stage, we only extract the instantiated data point at the specific time step $t_j$ required for local optimization. This unified sampling strategy ensures that the balanced representation of rare biological lineages is consistently preserved throughout the entire model training.

#### 1.5 Setting of the diffusion coefficient

Recall that the cellular differentiation is modeled by (1). The piecewise constant diffusion coefficient $\epsilon(t)$ used in previous discussion is considered as a hyperparameter. Thus we propose a simple approach to estimate it as a reference. One over simplified estimation strategy relies on the following crucial assumption: The evolution of the covariance matrix of the cell population, $V(t) = \text{Cov}(X(t))$, is assumed to be primarily determined by the diffusion intensity $\epsilon(t)$ during the intervals $[t_i, t_{i+1}), i = 0, 1, \ldots, m-1$. Specifically, it assumes that the contribution of the drift term $v(X(t), t)$ to the rate of change of $V(t)$ is negligible or effectively null. If the condition holds, the time evolution of the covariance matrix $V(t)$ is given by:

$$\left| \frac{dV(t)}{dt} \right| \approx \epsilon(t) I_d \quad \text{for } t \in [t_i, t_{i+1}) \text{and } i = 0, 1, \ldots, m-1, \tag{25}$$

where, $I_d \in \mathbb{R}^d$ is the identity matrix. We use the absolute value to cover the special situation where there might be a degeneration during the trajectory.

By the definition of $\epsilon(t)$, integrating Equation 25 over the interval $[t_i, t_{i+1})$ and yields:

$$|V(t_{i+1}) - V(t_i)| \approx \int_{t_i}^{t_{i+1}} \sigma(t) \mathrm{d}t = c_i (t_{i+1} - t_i) I_d \tag{26}$$

Let $\Delta t_i = t_{i+1} - t_i$ be the duration of the $i$-th inter-observation interval. Then, we can express the diffusion strength $c_i I_d$ as:

$$c_i I_d \approx \left| \frac{V(t_{i+1}) - V(t_i)}{\Delta t_i} \right| \tag{27}$$

Denote $\hat{V}(t_i)$ the estimation of $V(t_i)$. Considering $\frac{\hat{V}(t_{i+1})-\hat{V}(t_i)}{\Delta t_i}$ can be a non-diagonal matrix, we propose the following estimation for $c_i$:

$$\tilde{c}_i = \max_j \left| (\frac{\hat{V}(t_{i+1}) - \hat{V}(t_i)}{\Delta t_i})_{jj} \right|. \tag{28}$$

However, the assumption is too strong to hold in most situations. If $|V(t_{i+1}) - V(t_i)| = 0$ the assumption will lead to a mistake that there is no diffusion in the cellular differentiation; and on the other hand if $|V(t_{i+1}) - V(t_i)|$ is relatively large, it will cause an overestimation for the ignorance of the contribution by the drifts, i.e. the intrinsic cellular dynamics, to the change of variances. Thus, to control this problem we introduce a modification to the estimation (28):

$$\hat{c}_i = (1 - \lambda_{\text{snr}})\tilde{c}_i + \epsilon_{\text{min}}, \tag{29}$$

where $\lambda_{\text{snr}} \in (0, 1)$ is the signal-to-noise ratio (SNR), i.e., the ratio of the change of variances caused by drifts; and $\epsilon_{\text{min}} > 0$ is the minimum diffusion coefficient to avoid vanishing of the diffusion. Thus we can get the setting of $\epsilon(t)$:

$$\hat{\epsilon}(t) = \begin{cases} \hat{c}_0 > 0 & t = t_0, \\ \hat{c}_i > 0 & t \in (t_i, t_{i+1}], \quad i = 0, 1, \ldots, m - 1. \end{cases} \tag{30}$$

### 2 Supplementary Figures

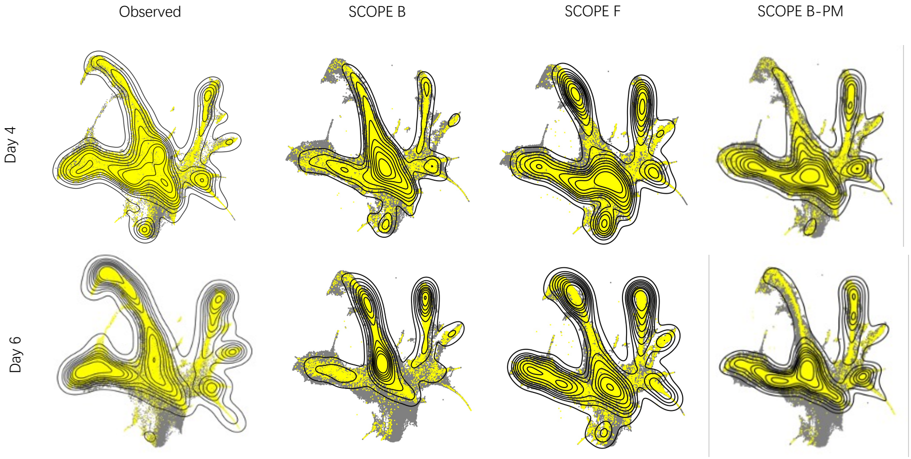


Figure S1: UMAP visualizations of the observed populations and the predicted snapshots density at Day 4 (upper) and Day 6 (lower) using SCOPE B, SCOPE F, and SCOPE B-PM on the haematopoietic development data.

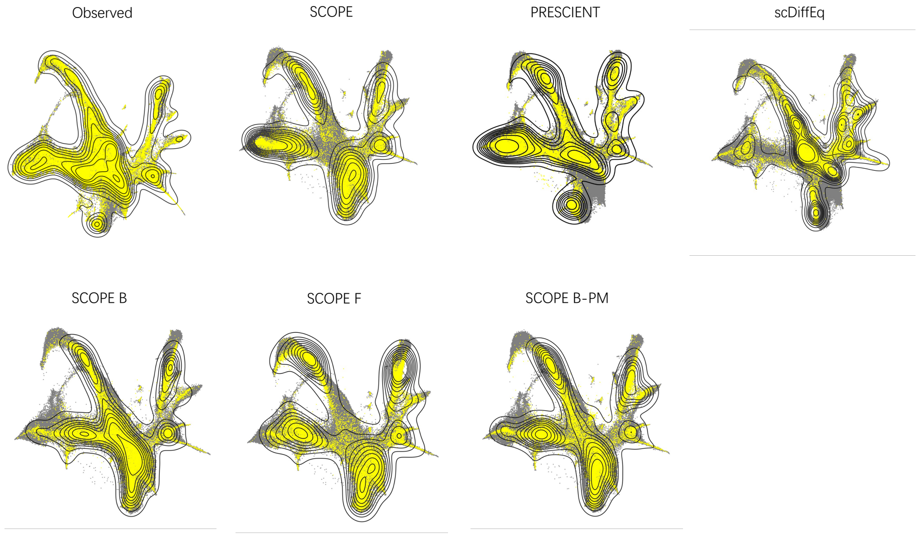


Figure S2: UMAP visualizations of the observed populations and the predicted snapshots density at Day 4 of the haematopoietic development data. Models were trained on Day 2 and Day 6 to predict the held-out Day 4 population using using SCOPE, PRESCIENT, scDiffEq and SCOPE variants.

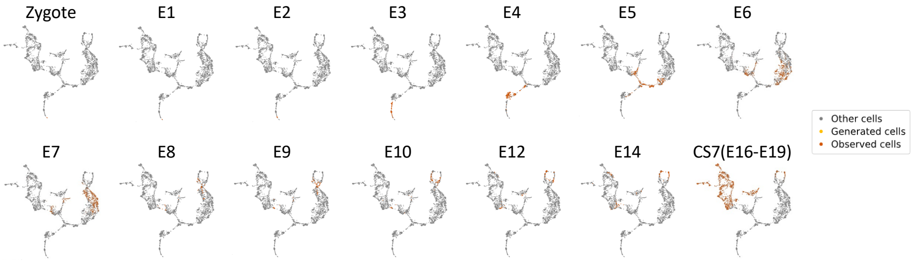


Figure S3: UMAP visualizations of the ground-truth populations at different developmental time points of the human embryonic development dataset.

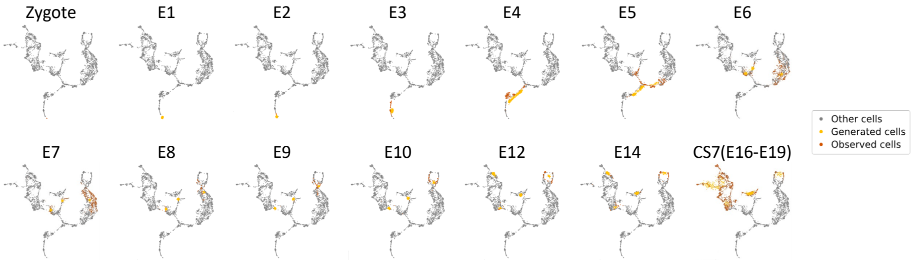


Figure S4: UMAP visualizations of the predicted snapshots at different developmental time points using SCOPE on the human embryonic development dataset.

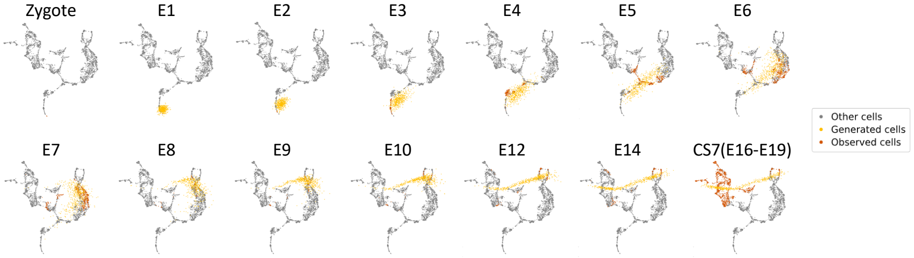


Figure S5: UMAP visualizations of the predicted snapshots at different developmental time points using PRESCIENT on the human embryonic development dataset.

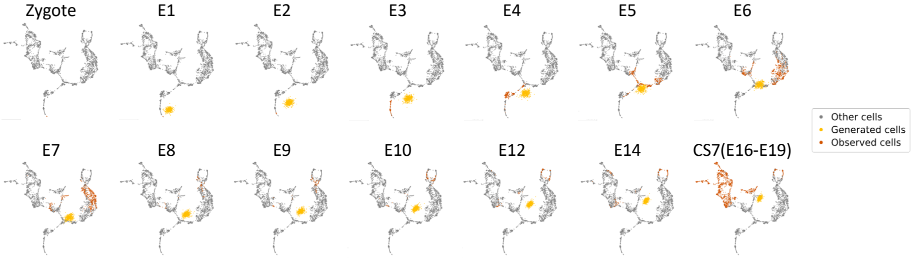


Figure S6: UMAP visualizations of the predicted snapshots at different developmental time points using scDiffEq on the human embryonic development dataset.

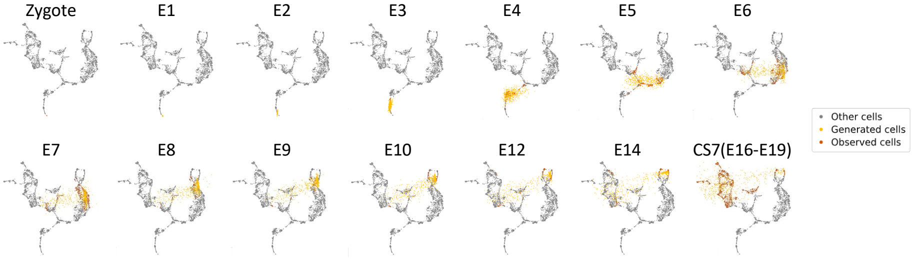


Figure S7: UMAP visualizations of the predicted snapshots at different developmental time points using NLSB on the human embryonic development dataset.

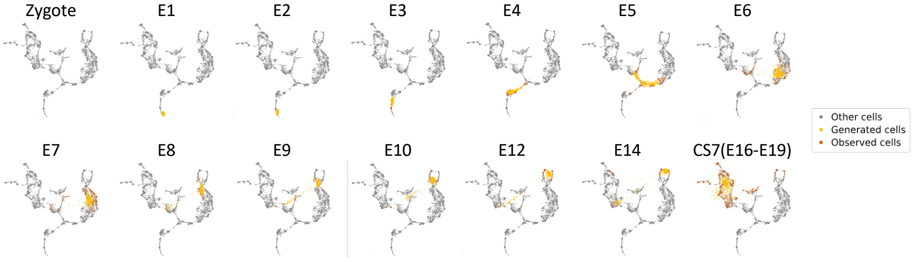


Figure S8: UMAP visualizations of the predicted snapshots at different developmental time points using SCOPE B on the human embryonic development dataset.

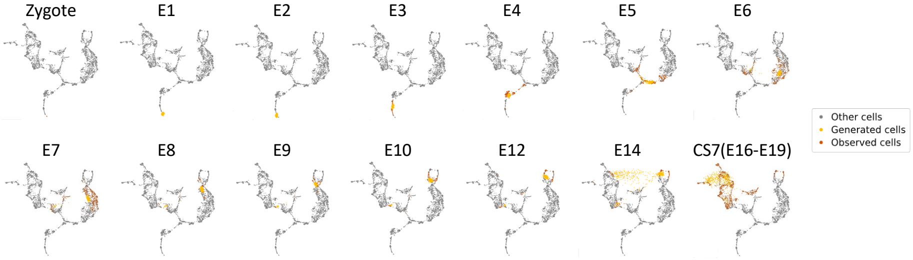


Figure S9: UMAP visualizations of the predicted snapshots at different developmental time points using SCOPE F on the human embryonic development dataset.

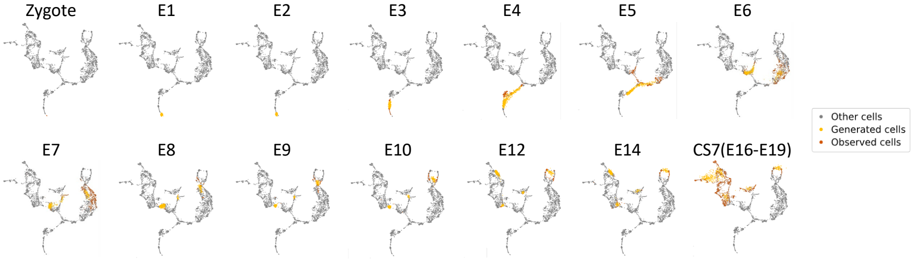


Figure S10: UMAP visualizations of the predicted snapshots at different developmental time points using SCOPE B-PM on the human embryonic development dataset.

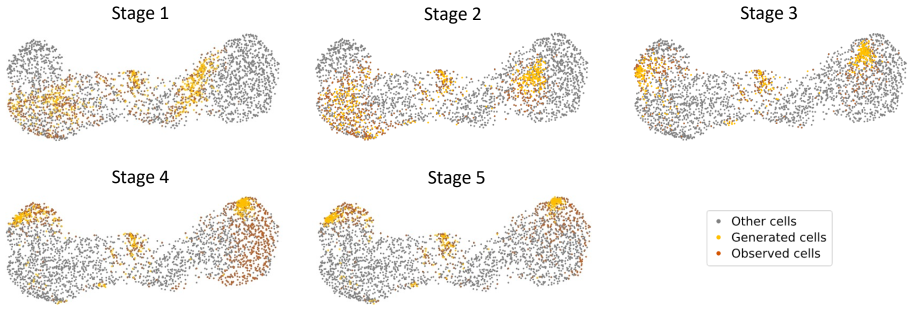


Figure S11: UMAP visualizations of the observed and generated cells by SCOPE at five discrete pseudo-time steps of the dataset of mouse bone marrow myeloid progenitors.

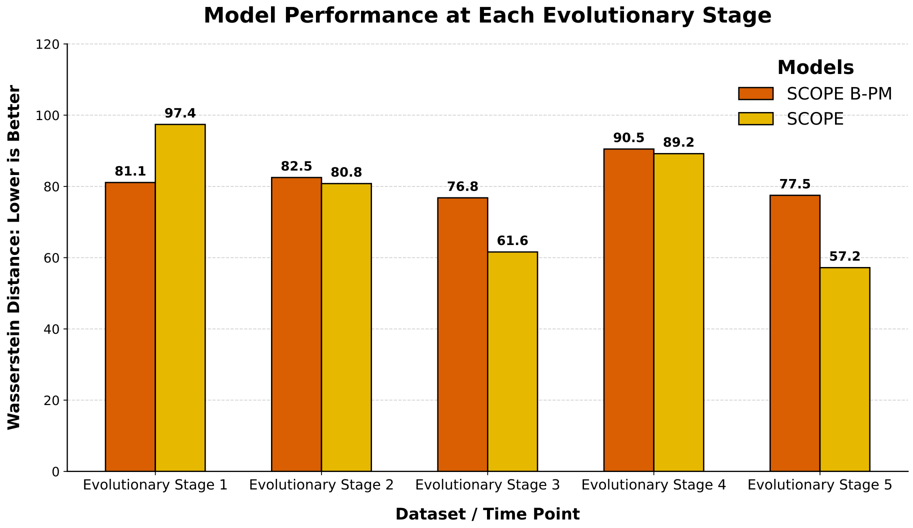


Figure S12: Quantitative evaluation of forecasting performance for predicting Evolutionary Stage 1-5 using SCOPE and SCOPE B-PM on the dataset of mouse bone marrow myeloid progenitors.

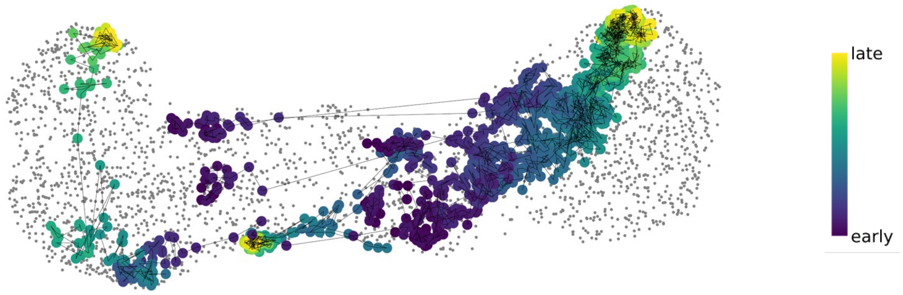


Figure S13: UMAP visualizations of trajectories simulated by SCOPE B-PM on the dataset of mouse bone marrow myeloid progenitors. The points are colored by simulation time step.

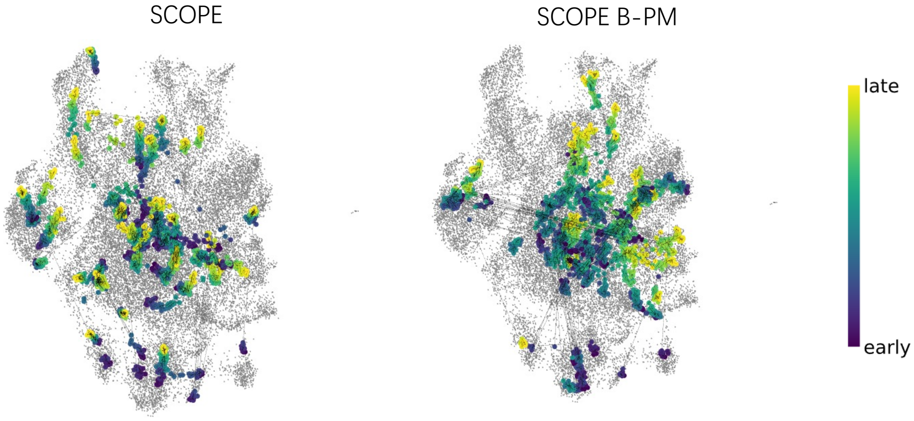


Figure S14: UMAP visualizations of trajectories simulated by SCOPE and SCOPE B-PM on the single-cell CRISPR screening dataset. The points are colored by simulation time step.

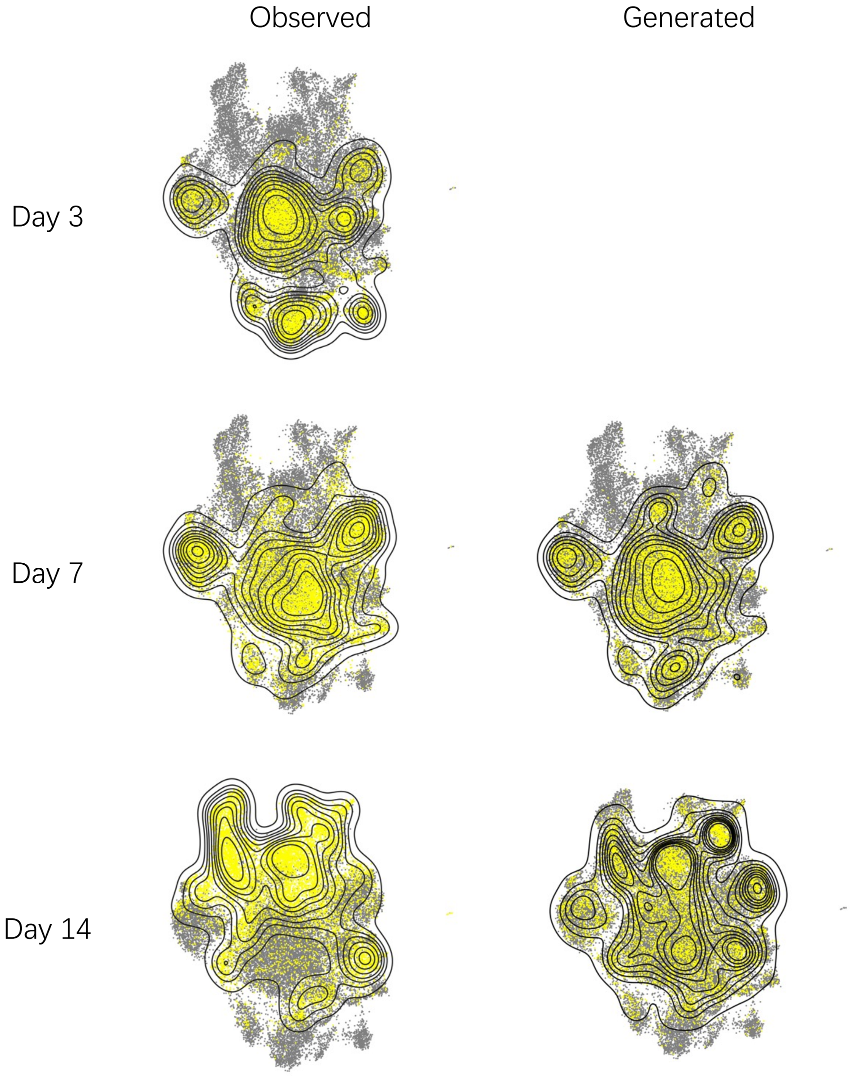


Figure S15: UMAP visualizations of the observed populations and the predicted snapshots density at Day 7 and Day 14 using SCOPE on the single-cell CRISPR screening dataset.

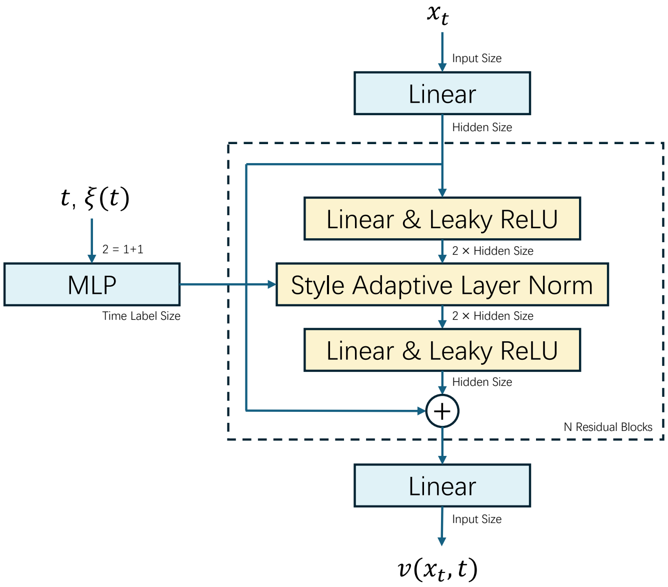


Figure S16: The SCOPE network architecture.

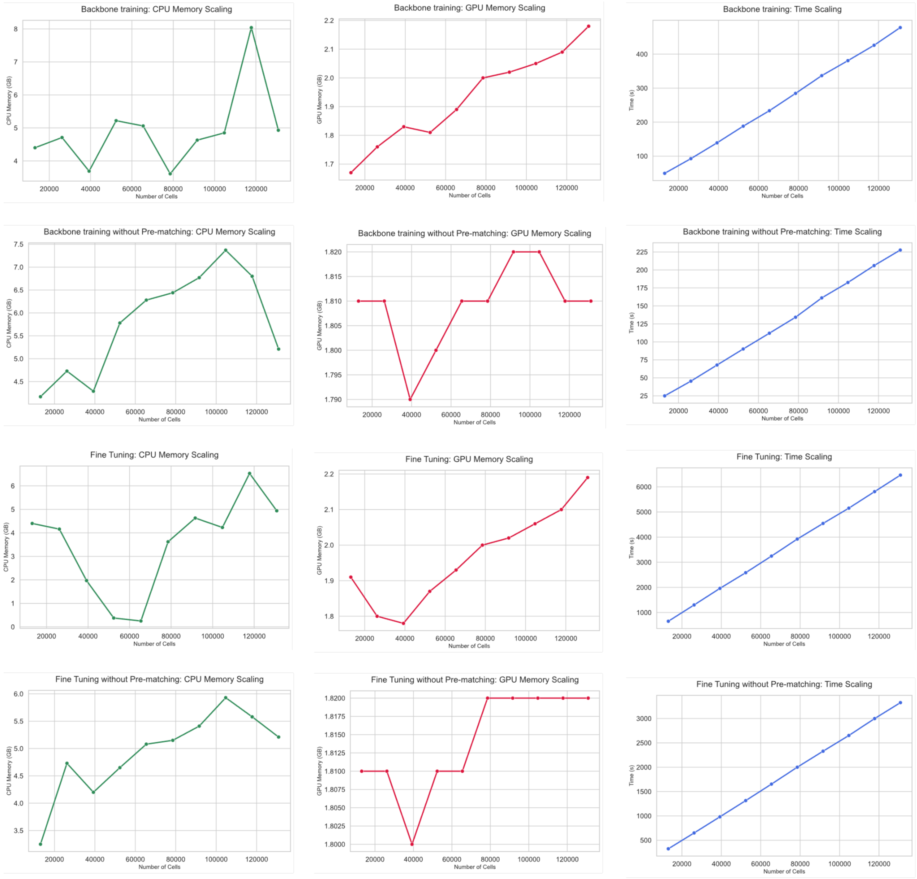


Figure S17: The scaling performance for the model's training components.

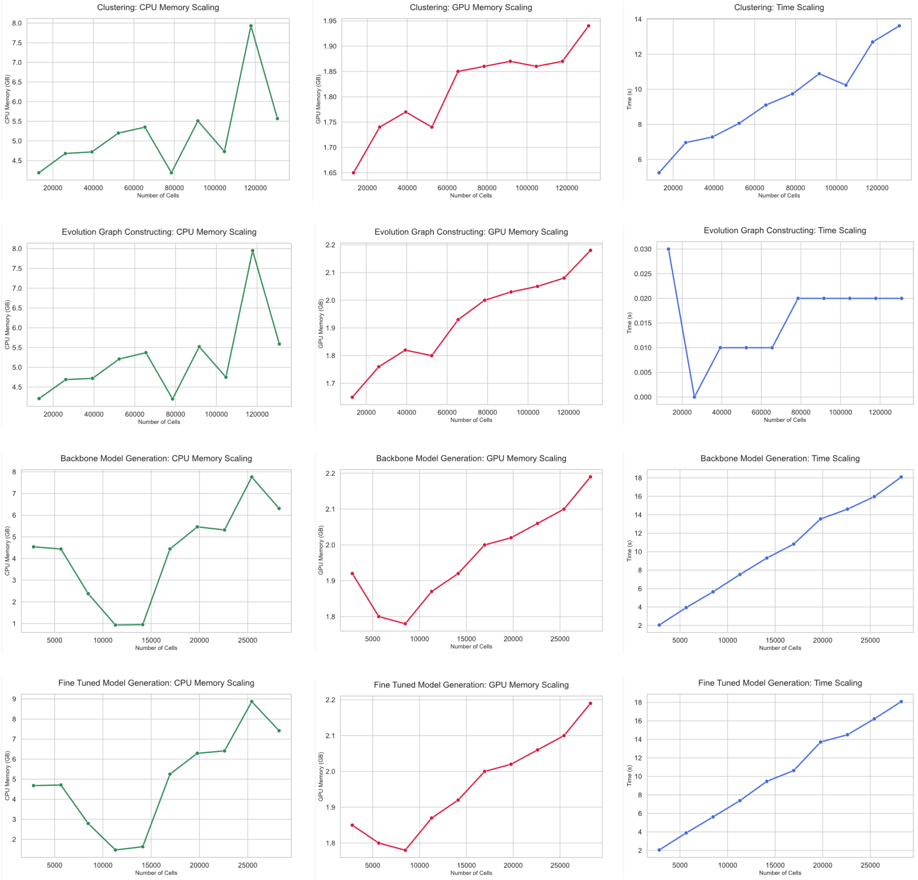


Figure S18: The scalability of ancillary data processing and post-training generation tasks. For the generation tasks, the x-axis ("Number of Cells") corresponds to the number of generated paths.

### 3 Supplementary Tables

| Dataset | Hidden Size | N Res. Blocks | Pre-training Epochs | Early Stop Patience | Fine-tuning Epochs |
| --- | --- | --- | --- | --- | --- |
| Weinreb *et al.*[5] | 128 | 4 | 40 | 8 | $4 \times 10$ |
| Zhao *et al.*[6] | 32 | 2 | 400 | 32 | $25 \times 16$ |
| Paul *et al.*[7] | 128 | 4 | 4000 | NA | $125 \times 32$ |
| Meyers *et al.*[8] | 128 | 4 | 200 | 32 | $25 \times 8$ |
| Maynard *et al.*[9] | 128 | 4 | 4000 | 32 | $125 \times 32$ |

Table S1: Experimental hyperparameters for all experiments.
